# Counting spatially unresolved fluorophores by modeling potential-dependent blinking kinetics

**DOI:** 10.64898/2026.12.09.772450

**Authors:** Lizhong Zhang, Ying Yang, Yuanqing Ma, Richard Tilley, J. Justin Gooding

**Author notes:** Contributing authors.

## Abstract

In stochastic optical reconstruction microscopy, overlapping fluorophore emission and repeated blinking complicate molecular counting, so that the number of localizations does not directly correspond to the number of fluorophores. Here we develop an input-driven hidden Markov model to estimate fluorophore numbers from spatially unresolved fluorescence on/off traces. The model links the applied potential sequence to single-molecule switching kinetics and accounts for continuous state transitions within finite camera exposures, and evaluates exact sequence likelihoods through reusable sparse count-state operators. We characterize Alexa Fluor 647 blinking experimentally and assess counting accuracy using traces constructed by randomly combining experimentally recorded single-molecule fluorescence trajectories. For constructed traces representing 20 fluorophores, the mean absolute error is 2.09 fluorophores, compared with 2.42 when applied potential signal is ignored, an event-frequency estimator (3.69), and passive dSTORM (7.46). Simulations further reveal that near-continuous ON observations make it harder to distinguish counts, identifying a limitation of binary aggregate measurements. Together, this framework enables accurate stoichiometry estimation in crowded spots and guides experimental condition that preserve counting information.

## 1 Introduction

Molecular counting helps quantify the composition of macromolecular assembles, including number of protein subunits within a complex, local protein copy numbers within cytokinetic machinery, and scaffold densities across subcellular organelles which is essential for under standing how nanoscale architecture governs biological function [1–5]. Fluorescence microscopy relies on specific labels attached to the molecules of interest to provide counting target, and advances in super-resolution imaging have extended spatial resolution a lot [6, 7]. Single-molecule localization microscopy (SMLM) – encompassing photoactivated localization microscopy (PALM) and stochastic optical reconstruction microscopy (STORM) – achieves nanometer-scale resolution by temporally separating emission events so that only a few set of fluorophores emits in each frame. [8–12]. However, super resolution does not automatically yield accurate counts. When multiple fluorophores reside within a complex or cluster smaller than the resolution, their stochastic emissions still merge into a single unresolved region of interest (ROI).

Existing fluorophores counting strategies face trade-off between overcounting and undercounting. In localization microscopy, organic dyes and fluorescent proteins take reversible transitions between emissive and dark states before permanent photobleaching, with drift and background fluctuations, repeated blinking causes more detections and substantial overcounting [13–17]. Grouping schemes use empirical and dark-time cutoffs to merge repeated detections [15, 16, 18], or summarize the distribution of blinking events [19]. However, threshold-based grouping methods have intrinsic dilemma: lower threshold split late reactivations of the same dye into different dyes leading to extra count, whereas higher thresholds merge distinct emitters that blink within close time leading to less count [15, 18]. On the other aspect, simultaneous multi emission event overlap within a frame, missed detection of low-photon bursts, photobleaching at high irradiance, and finite recording produce systematic undercounting [18, 20–23]. Another paradigm, single-molecule photobleaching (SMPB) step analysis, counts from discrete downward intensity steps with continuous activation and excitation [24–27]. SMPB relies signal-to-noise across a wide dynamic range to resolve steps. Increasing excitation light power sharpens step contrast at low counts but would enhance photobleaching and shot noise, which makes it difficult to distinguish step at high count [26, 27]. Bayesian nonparametric intensity-based method models fluorophore blinking, photobleaching and camera noise to rather than explicit step detection [28], which produces substantial sampling overhead on long trajectories.

These limitations motivate fluorophores counting from the statistical patterns of an unresolved fluorescence trace without assigning individual emission event to specific emitters [23, 29–32]. Rollins et al. introduced aggregate Markov framework about using single-fluorophore dynamic transitions to analyze the collective ON-OFF sequence of an unresolved region [29]. Subsequent related studies further determined that the integral of finite camera exposure contains molecular switching over each frame, rendering discrete observed frame-boundary states non-Markovian and requiring explicit description of in-frame trajectories [17, 23, 31]. In conventional direct STORM (dSTORM), fluorophores switching is passive decided by continuous illumination and chemical buffers, offering no external reference signal when multiple emitters overlap, while the explosion growth of multi-fluorophore combination states spaces creates a steep computational barrier to exact likelihood for inference [29]. Recently, there are some researches established that interfacial electrode potentials can reversibly modulate the dynamics of organic dyes to control its blinking actively [33–38]. Building on this capability, we previously developed electrochemically controlled STORM (EC-STORM), in which negative potentials suppress uncontrolled blinking and positive potentials trigger activation of blinking [39]. Beyond tuning average switching rates, this synchronized potential waveform is also a known input-driving reference signal across every frame, raising the question of whether this time could provide more information to substantially improve counting while involving in a sequence-level exact likelihood model.

Here we develop an input-driven fluorescence hidden Markov model (IDFHMM) that estimates fluorophore numbers from spatially unresolved fluorescence on-off traces acquired under synchronized electrochemical modulation. By calibrating a photophysical model of single Alexa Fluor 647 (AF647) molecules on DNA-origami nanorulers and performing in-frame activity via Gillespie-based Monte Carlo transition-observation kernels, IDFHMM switches different dynamic model of each frame based on applied potential to calculate exact sequence likelihood of each candidate fluorophore count. To make exact inference tractable across of large scale of frames and large ROI ensembles, we use precomputed sparse forward operators that decouple trace-dependent evaluation from model-dependent coefficients calculation. And we achieve frame likelihood calculation acceleration by about 136-fold at 20 counts without numerical loss. Comparing with existing eight methods based on the same ground-truth composites constructed from held-out experimental trajectories, retaining active potential-modulating timing significantly improves high-count accuracy over both input-marginalized control and passive dSTORM. In the meanwhile, this work also investigates how density of ON event and acquisition time govern the ability to distinguish fluorophore counts.

## 2 Results

### 2.2 Applied potentials reshape single-fluorophore blinking

To estimate how many fluorophores contribute to an unresolved spot, an accurate and independent model describing how dye switches under identical imaging condition is necessary. Thus, to acquire unambiguous single-molecule trajectories without multi-dye overlap or pre-acquisition bleaching, we modify custom DNA-origami nanorulers on indium tin oxide (ITO) slides. Each nanoruler takes three AF647 binding sites spaced 80 nm apart, in the scope of SMLM resolving ability, which makes it feasible to geometrically verify. There are Alexa Fluor 488 (AF488) reference markers interleaved as reference markers for focusing prior to 640 nm laser on, avoiding fluorophores’ pre-photobleaching. Using total internal reflection fluorescence (TIRF) microscopy, we compared passive direct STORM (dSTORM, recorded without potential modulation) against EC-STORM (with synchronized potential modulation). The potential setting is a square-wave with 2s period alternating between *−*1.0 V (80% of each cycle) and +0.3 V versus Ag/AgCl (20% duty cycle), shown as Fig. 1c and Supplementary Figs. 1–3. Scoring each frame as ON (above the threshold) if we detect the fluorophore and OFF otherwise reveals a clear visual contrast: dSTORM performs sparse and random bursts, EC-STORM performs switching activity in response to the periodic +0.3 V pulses (Fig. 1c).

**Fig. 1:**
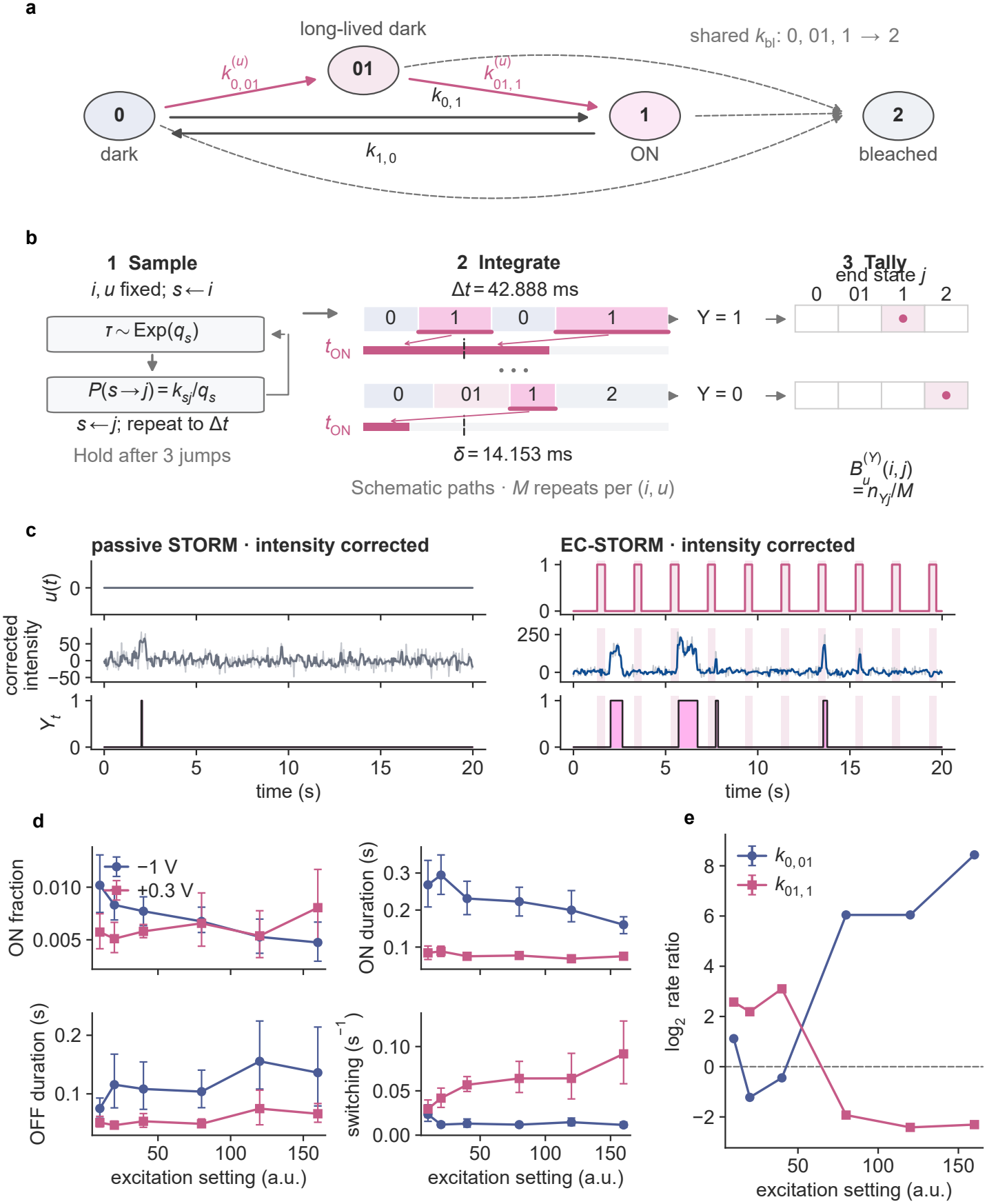
Electrochemical modulation of single-fluorophore blinking and an input-conditioned observation model. **a**, Four-state model for Alexa Fluor 647 (AF647) molecules on DNA origami. The model comprises a short-lived dark state (0), a long-lived dark state (0_1_), an ON state (1), and an absorbing bleached state (2). Magenta arrows highlight the input-sensitive transitions between states 0 and 0_1_ and from state 0_1_ to state 1. Dashed arrows indicate bleaching from each unbleached state. **b**, Gillespie-based Monte Carlo estimation of the joint transition-observation kernel. For fixed input *u* and initial state *i*, trajectories are simulated over Δ*t* = *t*_frame_ + *t*_delay_. The accumulated emissive time during the exposure is compared with a threshold *δ* ms to determine the observation *Y* . Joint frequencies of *Y* and frame end state *j* across M simulations estimate the kernel entries. **c**, Representative 20-s traces under dSTORM and EC-STORM, showing the input, background-corrected fluorescence ROI intensity and binary observation *Y*_*t*_ . *u* = 0 and 1 denote -1 and +0.3V for EC-STORM, respectively; pink shading marks the input intervals. Intensity traces in the middle row are displayed as three-frame moving medians for visualization. **d**, With potential modulation, ON fraction, mean ON and OFF durations, and OFF-to-ON switching frequency at relative excitation settings of 10, 20, 40, 80, 120 and 160 a.u. Magenta squares and blue circles distinguish two potentials condition as labelled. Durations estimates include only complete ON and OFF intervals within periods of constant input. Points show means across six experiments; error bars indicate 95% confidence intervals obtained with 2000 resamples. **e**, Fitted input-sensitive rate ratios, expressed as log_2_(*k*_+0.3V_*/k*_*−*1V_), for 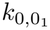 and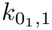 across excitation settings. The dashed line at zero denotes equal rates at the two potentials.

**Fig. 2:**
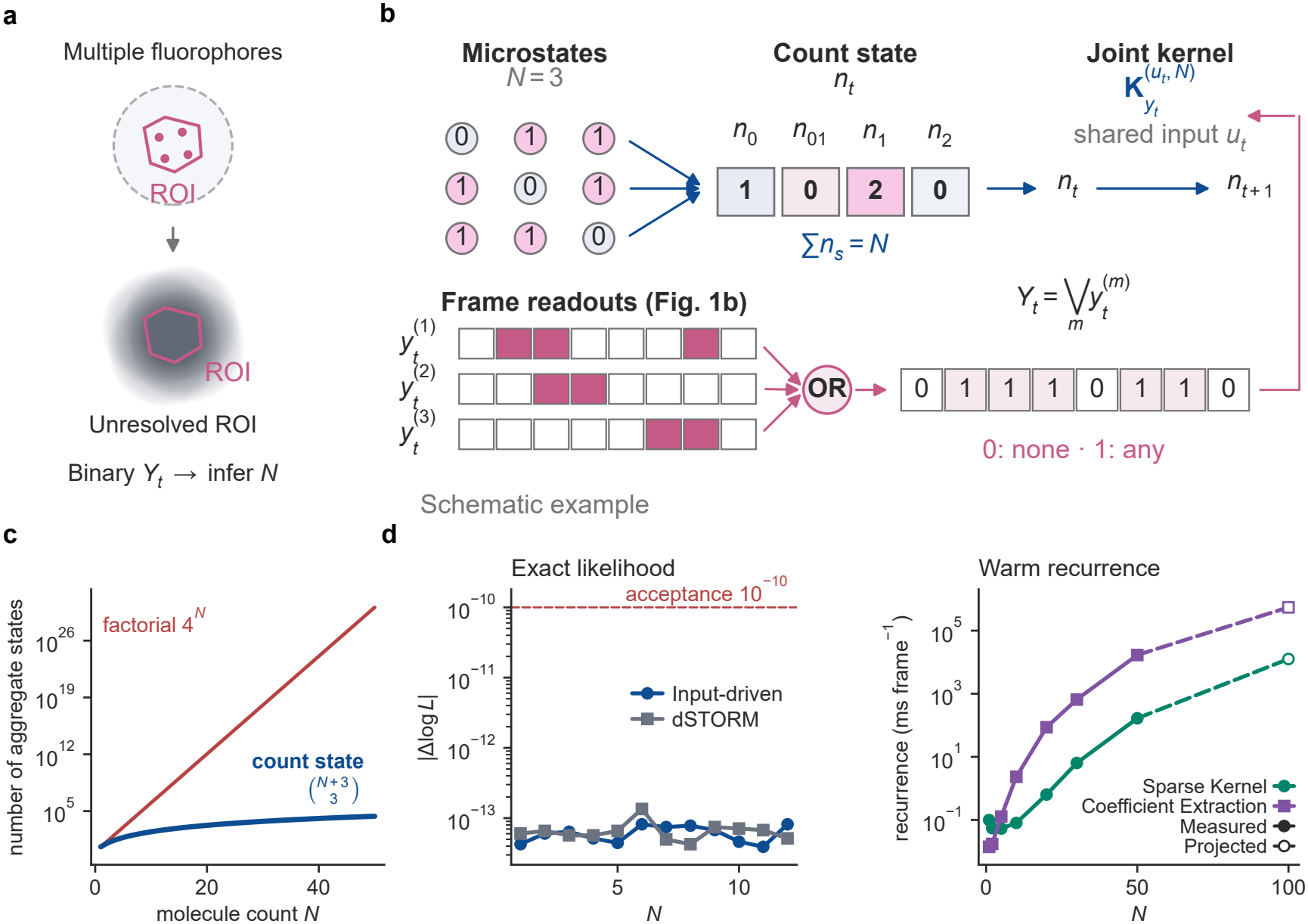
Count-state HMM and reusable sparse likelihood evaluation. **a**, Inference of fluorophore number from an unresolved ROI. **b**, Each molecule’s hidden state aggregates with others’ to determine the count state. Count state vector evolves through a joint kernel 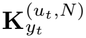 under shared input *u*_*t*_. The observation state *O*_*t*_ is ON if at least one fluorophore is observed ON. **c**, State-space size as a function of fluorophore number. Explicit enumeration labeled representation contains 4^*N*^ states, whereas the count-state representation contains 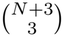 states and grows as *N* ^3^. **d**, Numerical agreement and recurrence cost of sparse forward evaluation. Left, maximum absolute log-likelihood difference between the reusable sparse and reference coefficient-extraction implementations across 30 sequences of 2000 frames per candidate count. Both differences remain far below the numerical tolerance for N = 1-12 in both the input-driven and dSTORM configurations. Right, per-frame recurrence for reusable sparse kernel and general coefficient extraction. Solid curves and filled symbols denote measured values; dashed lines and open symbols denote projections.

**Fig. 3:**
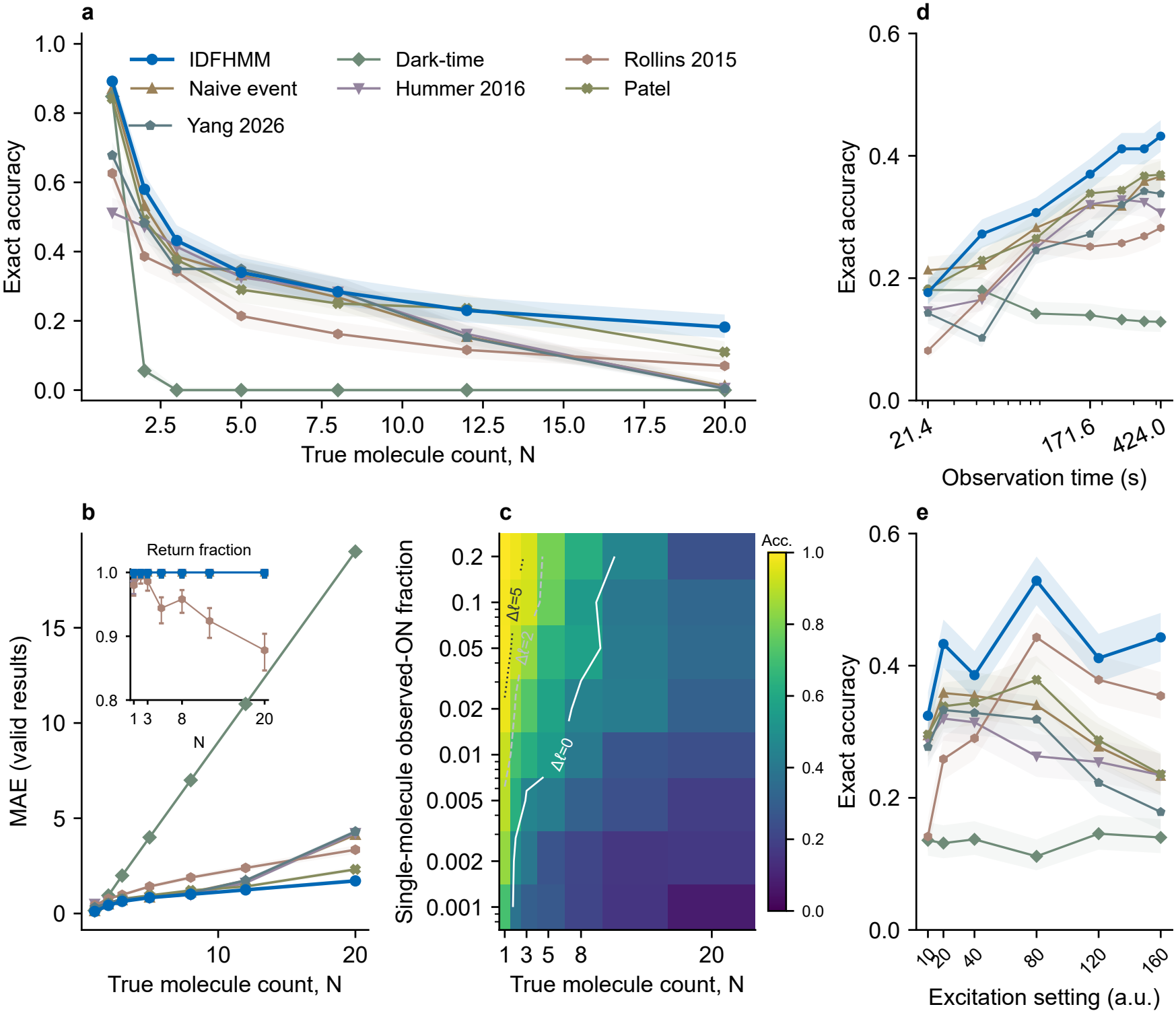
Simulation benchmarks and constraints on counting accuracy. **a**, Exact counting accuracy, 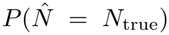, for IDFHMM, Naive event, Dark-time, Hummer 2016, Rollins 2015, Patel and Yang 2026. Benchmarks use simulated binary aggregate trajectories at *N*_*true*_ = 1, 2, 3, 5, 8, 12, 20, with 500 trajectories per count. Exact accuracy uses all trajectories, with non-returns counted as incorrect. **b**, Mean absolute error (MAE) among valid returned estimates for the same benchmarks. The inset shows the fraction of trajectories yielding a valid estimate. **c**, IDFHMM exact accuracy as a function of true count and the single-molecule ON fraction, using 200 trajectories per condition. Color indicates exact accuracy, and contours show the median likelihood margin, 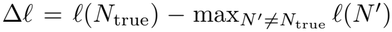, at levels of 0, 2 and 5. **d**, Seven methods’ accuracy change versus observation time. Each point pools 200 trajectories from each of the seven true counts, giving 1400 trajectories per sampling point. Duration conditions share truncated versions of the same trajectories. **e**, Exact accuracy versus relative excitation setting for the same seven methods at setting of 10, 20, 40, 80, 120 and 160 a.u. Each point pools 100 trajectories from each of the seven true counts, giving 700 trajectories per setting. Accuracy and return-fraction intervals use the Wilson method; MAE intervals use percentile bootstrap resampling of valid estimates.

In order to quantify how potential modulates blinking across optical excitation intensity, we measure four common observables, ON fraction, mean ON duration, mean OFF duration and OFF-to-ON switching frequency with six 640-nm laser settings from 10 to 160 a.u. (where 1 a.u. approximately equals to 2 mW from objective output), shown in Fig. 1d. Following all six excitation settings, individual ON interval are consistently shorter at +0.3 V ( *∼*0.08–0.10 s) than at *−*1.0 V, where mean ON duration at negative potential decreases from 0.29 s to 0.16 s with excitation power growing. In the meanwhile, OFF durations are consistently lower at positive potential, which elevates OFF-to-ON switching frequency to *∼*0.03–0.09 s^*−*1^, whereas *−*1.0 V strongly suppresses reactivation within the whole range. Notably, at positive potential, shorter ON durations (Fig. 1d top right) and more frequent OFF-to-ON switching (Fig. 1 bottom right) combine to produce very similar overall fraction of ON fraction to that observed at *−*1.0 V at intermediate excitation settings (40–120 a.u.). Consequently, estimators relying solely on overall localization statistic obscure the underlying electrochemical modulation, while a temporal model based on applied potential can extract the underlying information to distinctly explain the fluorophores switching dynamics.

For quantitatively describing fluorophore’s potential-dependent behavior, we represent its photophysical process as a four-state continuous-time Markov chain (Fig. 1a). Because continuous cycling between the ground and excited states occurs on a nanosecond timescale, which is much faster than the exposure time of tens of milliseconds, we coarse-grain this process as ON state (1). Then we define short-lived dark state (0), long-lived dark state (0_1_) and irreversible photobleached state (2) accessible from all other states. Based on the prior mechanistic studies, this model only allows two transition rates 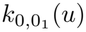 (*u*) and 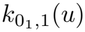 (*u*) vary with the applied potential *u*, while sharing *k*_0,1_, *k*_1,0_, and *k*_bl_ across both potentials [35, 37, 40, 41]. As shown in Fig. 1e, we perform two potential-dependent log-rate ratios log_2_(*k*_+0.3 V_*/k*_*−*1.0 V_) significantly depart from zero. At 10–40 a.u. excitation powers, positive potential strongly accelerates recovery out of the long-lived dark state 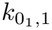, while higher excitation powers shift the fluorophore’s response to potential.

Using these continuous-time rates to describe discrete frames also requires to address the observation states coupling caused by exposure integration. Each observation of each frame is not only the state instantaneously at frame boundary, but the result of integrating of the frame interval. Because multiple transitions can occur within a frame, a dye may stay in the ON state long enough to make the camera readout of this frame ON and return to dark states before the frame ends. Conversely, a dye also can be in ON state at the end of frame with shorter holding time than detection threshold. This dependence on the in-frame process renders the binary sequence non-Markovian, which has already been proven previously [17]. Therefore, we build an input-conditioned joint transition–observation kernel via a Gillespie-based Monte Carlo procedure to connect the exact Markovian evolution with in-frame dynamics (Fig. 1b). For each frame, there would be a start state and input signal *u*. We then simulate continuous-time trajectories across the whole effective frame length Δ*t* (2*×*10^4^ times for rate optimization and 10^5^ times for kernel construction) and get frequencies of each combination with paired end-of-frame hidden state and the observation binary readout. With MLE alignment of the hardware trigger delay (119.24 ms, shown in Methods and Supplementary Information), our model can present the exact probability of each single-fluorophore trajectory following any applied signal.

### 2.2 Sparse count-state operators enable scalable exact likelihood inference

When several fluorophores occupy an unresolved spot, binary frame-level trajectories enable counting, without relying on intensity decomposition susceptible to uniformity of illumination or camera noise. From the view of binary aggregation, the unresolved spot performs ON observation state *t* ( *O*_*t*_ = 1) whenever at least one fluorophore produces a detectable emission, OFF ( *O*_*t*_ = 0) when every fluorophore remains undetected within a frame interval, which is a logical OR relation (Fig. 2a,b). At the view of one frame, three fluorophores and ten fluorophores can produce identical observation, ON or OFF. However, for a long sequence, different counts present distinct statistical characters about the lengths of dark durations, responses to the positive potential pulses and activities by photobleaching. Rather than assigning individual localizations to specific molecules, IDFHMM uses the calibrated single-dye dynamic model to calculate the exact likelihood of the entire observed sequence for each candidate count *N*, and the maximum candidate 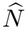 is the final inference count of the trajectory.

We provide a strategy to make it feasible to calculate exact likelihood of trajectories among different candidate counts. At first, evaluating exact likelihood of one sequence directly seems impossible because listing all fluorophores’ combination situations would require 4^*N*^ joint states— exceeding 1.09 *×* 10^12^ at *N* = 20 as exponential explosion. However, with the assumption that fluorophores in the same region keeps identical dynamics and independent evolution under same input potential, removing labels of the fluorophores would not change the aggregate dynamics. For an instance, two of three fluorophores are in the ON state, one is in the short-lived dark state, no matter which position the dark fluorophore occupy, the 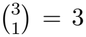 microstates produce the same unlabeled count state 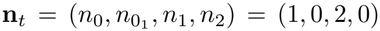 (Fig. 2b). Replacing listing all microstates with count state reduces the state space from 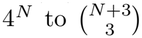, growing as *O* (*N* ^3^) with just 1771 count states at *N* = 20 and 12341 states at *N* = 40 (Fig. 2c). Secondly, with above strategy, we avoid listing all orders of each count state, but we still need to enumerate all 2^*N*^ –1 subsets of one or more ON fluorophores when we compute the probability of an aggregate ON frame. Obviously, considering the completeness of binary observations, aggregate OFF is the complement set, which requires all fluorophores undetected. Therefore, using unconditional count-state transition probabilities to subtract the probability of aggregate OFF state, we can get the exact aggregate ON operator. These unconditional and all-OFF probabilities both can be extracted form the polynomial generating function (details in Methods and Supplementary Information).

Then, we make large-scale ROIs counting feasible by decoupling model-dependent operator assembly from trajectory-specific likelihood estimation. The probabilities of count state transition only depend on the binary input *u*_*t*_ *∈ {*0, 1*}* and binary observation *O*_*t*_ *∈ {*0, 1*}* (only these two values) once the kinetic parameters and candidate count fixed. This calculation process is totally independent of any trajectories. Meanwhile, we find that irreversibility from photobleaching produces multiple structural zeros across count-state transition matrix, the reason of which is the number of bleached state *n*_2_ would never decrease leading to significantly reduction of the number of count states. Thus, we can pre-compute four forward sparse operators 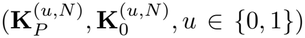 for each candidate count *N* eliminating the storage and computation of all structural zero elements. With the pre-built operators, frame-level recurrence across all frames and even hundreds of ROIs’ trajectories only requires fast matrix–vector products to get the likelihood. For numerical precision, shown in Fig. 2d left, we use 30 simulated 2000-frame trajectories per count from *N* = 1 to 12 to compare the log-likelihoods from reusable sparse operators with polynomial coefficient extraction. The difference is about 10^*−*13^, which is much lower than the acceptance threshold 10^*−*10^. Reusable operators scheme reduces per-frame recurrence time by *∼*29-fold at *N* = 10 and *∼*136-fold at *N* = 20 (Fig. 2d, right). Furthermore, we provide parallel operators construction and recurrence on GPU platform. At *N* = 40, the operator construction time takes only *∼*20 s on a desktop GPU compared to *∼*4200 s on a CPU (see Supplementary Fig. 4), rendering exact likelihood scans for aggregate counting practical at large scale.

### 2.3 Dark-frame information limits counting accuracy

Considering the dyes’ labeling ratio and background variations, we first benchmark counting accuracy by simulating aggregate trajectories with exact ground truth. Using single-fluorophore calibrated kinetic parameters from experimental single-molecule trajectories at 20 a.u. excitation power, we simulated more independent single-fluorophore trajectories. Then, we get composites randomly sampling from these single-fluorophore trajectories at *N*_true_ = 1, 2, 3, 5, 8, 12, and 20 (500 trajectories per count), and compare IDFHMM with six binary estimators: empirical bursts normalization (Naive event), dark-time merging, event-frequency estimator adapted from Yang et al. [42], model-independent blinking-event method of Hummer et al. [19], aggregate Markov scalarization-based estimator of Rollins et al. [29], and HMM-based convolution model of Patel et al. [23] (Fig. 3a,b). It is obvious that most methods perform closely at low counts *N*_true_ = 1– 3 (except Dark-time, which degrades rapidly due to more complex OFF situations with count increasing). With count grows, performance starts to diverge. At *N*_true_ = 20, IDFHMM achieves accurate counting in 18.2% of trajectories, outperforming Patel (11.0%), Rollins (7.0%), and the rest four methods estimate lower ( *≤* 1.2% each; Fig. 3a). Furthermore, accuracy only exhibits the exact right estimation, which cannot reflect the counting bias level: small or catastrophic deviation? We thus provide the mean absolute error (MAE) (Fig. 3b). At *N*_true_ = 20, IDFHMM yields a MAE of 1.71 fluorophores, compared with 2.32 for Patel, *>* 3.3 for Rollins, and *>* 4.0 across the rest methods.

What makes one blinking sequence more informative about fluorophore number than another? With the aim of mapping physical regimes where binary trajectories remain identifiable, we calculate IDFHMM accuracy across two dimensional constants of true molecule counts (1, 2, 3, 5, 8, 12, 20) and single-fluorophore ON fractions (0.001 to 0.2). We also overdraw contours of the median log-likelihood margin 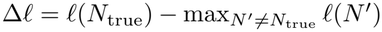, quantifying the competing advantage of the likelihood of the true count competing with the maximum of the other candidate counts (Fig. 3c). It is clear when a few fluorophores occupy the ROI (*N*_true_ *≤* 3), the more frequent we detect each fluorophore, the higher accuracy we can get, reaching the margin beyond Δ*ℓ >* 5 which represents high identifiability. We believe more blinking events provide more kinetic evidence instead of occupying continuous timeline. However, at higher counts (*N*_true_ *≥* 8–20 and more), this trend is no longer monotonic. Higher ON fraction only can enhance the accuracy to one peak at intermediate fractions ( *∼*0.005–0.02), after which the accuracy decreases with more frequent ON events. Physically, binary counting strategy relies on the edges of ON-OFF transition providing information. Once frequent ON events happen, the dark frames become sparse, the trajectory would become saturate with more continuous ON intervals. The condition takes moves to the right region of Δ*ℓ* in Fig. 3c, making *N* and *N* + 1 fluorophores nearly indistinguishable. The above dark-frame information principle explains how excitation and electrochemical control of blinking affect the counting performance. We simulate trajectories sets at seven ground-truth count with different observation length from 21.4 s to 424.0 s (1400 trajectories per time). IDFHMM’s accuracy monotonically increases from 17.6% to 43.2 %, better than all six methods after the second length (Fig. 3d). Longer acquisition benefit inference in two ways: on the one hand, more electrochemical modulation signals and compatible blinking edges provide more information. On the other hand, gradual photobleaching makes the density of ON events down, restoring more blinking edges and provides the main identifiable information source (whereas Dark-time grouping strategy degrades heavily at high counts). But as shown in Fig. 3e, the counting accuracy responds non-monotonically to different excitation settings across 10, 20, 40, 80, 120 and 160 a.u. (700 trajectories per setting, using experimental kinetic parameters from real samples). IDFHMM still outperforms than all six methods with highest accuracy at 80 a.u. excitation setting, moderating to *∼*41–44% at 120–160 a.u. Consistent with Fig. 1d, excitation setting near 80 a.u. can shorten ON duration and accelerate switching under electrochemical control, which suppresses ON-event saturation. Higher excitation settings takes earlier photobleaching, making the effective observation window shorter with less information.

### 2.4 Active modulation timing improves experimental composites counting

To evaluate fluorophores counting performance on real experimental data, a key challenge is requiring ground-truth count that is not confounded by uncertainty from sample preparation: in multi-site biological complexes or densely nanostructures, imperfect labeling efficiency leads to stochastic dye number, while homoFRET takes effect at distances under 10 nm [5, 43]. With the aim of retaining genuine measurement noise, drift, background fluctuations and fluorophore’s dynamic heterogeneity with exact ground truth count, we build known-count composite benchmarks from single-fluorophore experimental trajectories on DNA-origami nanorulers. In Fig. 4a bottom, left is a raw single frame, the right is the final localization reconstruction image of the same region, clearly showing the three single AF647 spaced with 80 nm to guarantee the quality of single-fluorophore trajectory. At 20 a.u. excitation setting, we align 81 ROIs as calibration and 95 ROIs as held-out test pools. Then we construct composites dataset for *N*_true_ = 1 to 20 count (200 random composites per count) from held-out pools via logical OR (Fig. 4a, top).

**Fig. 4:**
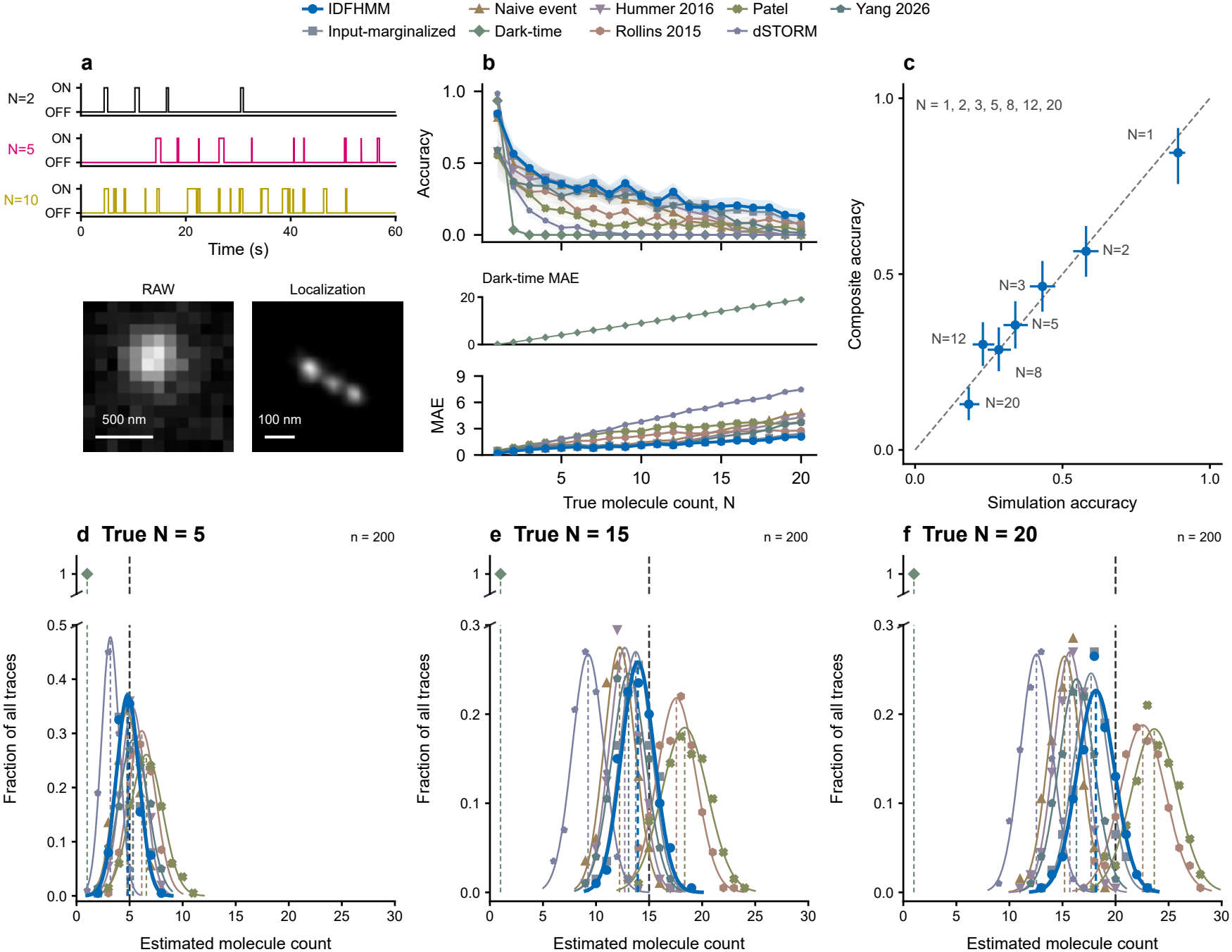
Known-count benchmarks constructed from experimental single-fluorophore trajectories. Composite observations were constructed by combining specified numbers of experimental single-fluorophore trajectories randomly. Each true count from 1 to 20 was represented by 200 composites generated from held-out acquisition groups. **a**, Representative binary traces for *N*_*true*_ = 2, 5 and 10 (top), with a raw single-frame ROI (RAW) and a multi-frame localization reconstruction from a separate sample region (bottom). The two images show different fields of view of the same candidate region; scale bars, 500 nm (RAW) and 100 nm (Localization). **b**, Exact counting accuracy (top) and MAE (bottom) for the nine methods. The inset displays the Dark-time MAE on a separate scale. **c**, Comparison of IDFHMM exact accuracy between simulated and experimental-composite datasets at *N*_true_ = 1, 2, 3, 5, 8, 12 and 20. Each point represents one true count. The dashed diagonal indicates equal accuracy. Horizontal error bars show 95% Wilson intervals for simulated data; vertical error bars show 95% bootstrap intervals for experimental composites, while bootstrap resampling based on source data describes variability within the available source pool. **d-f**, Distributions of estimated molecule counts at *N*_true_ = 5, 15 and 20, respectively. Symbols show observed normalized fraction by the total number of trajectories; curves show descriptive Gaussian fits. Dashed lines mark fitted centers, dark ones mark the true counts; Dark-time yields a point mass at one. Slashes indicate axis breaks. One Patel estimate of 32 at *N*_true_ = 20 lies outside displayed 0-30 range but remains included in all statistics.

We design a two-tier comparison to investigate the value of input-driven timing for inference and the advantages of active modulation during acquisition. At first, we take input-marginalized control experiment for the same EC-STORM trajectories that only use one kernel—combined with two matrix weighted by duty fractions (80% for OFF, 20% for ON in this experiment) instead of two matrices switching. Compared with full IDFHMM switching between positive and negative kernels synchronously with each frame’s applied potential, their difference specifically isolates the performance gains from the synchronous modulation signal. At *N*_true_ = 20, modulation timing benefits counting by improving MAE from 2.42 fluorophores to 2.09 fluorophores and doubling accuracy from 6.5% to 13.0 % (Fig. 4b). Then, based on the same EC-STORM composites, event-frequency counting method adapted from Yang et al. [42] presents an MAE of 3.69 fluorophores (1.5% accuracy), which confirms IDFHMM indeed takes greater precision than the other six methods. We also perform SMPB intensity step analysis [27], whose returning valid estimates is pretty low (11 of 200 composites) at *N*_true_ = 20 with an MAE of 17.64 (Supplementary Table 1). Then, we compare another intensity-based Bayesian nonparametric counter of Bryan et al. [28] with 4.5% accuracy and an MAE of 5.81 fluorophores (mean estimate 15.08*±*4.67, Supplementary Fig. 5). Secondly, we also take passive dSTORM to acquire single-fluorophore trajectories under 405 nm activation light. Using the same structure model without input-driven signal (which is set to zero, no kernel switching), we get the MAE of 7.46 fluorophores and 0% accuracy at *N*_true_ = 20 (Fig. 4b), demonstrating that coupling active electrochemical modulation with time-aware full-sequence inference significantly pushes the effective upper limit of high-density molecular counting.

## 3 Discussion

The improvement on the same experimental composites points to a second role for the input potential. Besides physically modulating how AF647 blinks, the potential timing provides a temporal reference for guiding the probabilistic decoding of overlapping fluorescence trajectories. Previous milestones provide stable foundation of this puzzle: Rollins et al. [29] proposed aggregate Markov architecture for counting without requiring assignment the specific composition of emitters for each ON frame, Patel et al. formulated continuous in-frame dynamics of fluorophore due to finite camera exposures and gave rigorous proof [17, 23], and our group previous EC-STORM work introduced reversible electrochemical active control of fluorophore’s dynamics [35, 39, 42]. The IDFHMM proposed in this work seamlessly unifies these three threads and evaluates each frame using the transition–observation kernel related to the specific potential applied. This frame-level synchronization let full input-driven signal inference outperform not only passive dSTORM (which has no active control and reference) but also input-marginalized estimation run and those event-frequency estimators. Remarkably, this performance enhancement takes effect when we compress fluorescence intensities to one-bit ON/OFF value per frame. At *N*_true_ = 20, IDFHMM outperforms both step-analysis SMPB [27] and Bayesian nonparametric inference [28] on the same experimental dataset, showing that modulation timing counting compatible with binary trajectory can outweigh raw amplitude information.

In the aspect of computation, we combine symmetry-reduced count states with pre-constructed sparse forward operators eliminates the bottleneck that has long hindered exact aggregate Markov likelihood estimation from large-scale experimental trajectories [29, 31]. Using state-occupancy counts instead of factorial labels for each molecular, this work compresses the hidden state space from exponential (4^*N*^ ) to cubic 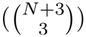 scaling, while we obtain the aggregate ON operator by complement avoiding enumerating 2^*N*^ *−*1 ON fluorophores’ combinations. It is equally necessary to decouple the operator construction from trajectory forward recurrence, which means sparse kernels can be only pre-calculated once with calibrated kinetic parameters and can be reused across hundreds or thousands of trajectories from the same view at the same condition. With desktop-level GPU acceleration, construction of operator at tens of molecules count only can finishes in tens of seconds preserving double-precision likelihood exactness without state pruning or approximations. This counting workflow is compatible with high-throughput super-resolution imaging.

Viewing molecular counting through trajectory identifiability also clarifies why optimal imaging conditions depend on the expected stoichiometry of the target. There is no static optimal duty cycle for better counting: at low counts (*N ≤* 5), higher single-molecule ON fractions can maximize observed ON events, whereas at crowded counts (*N ∼*15–20 or more) it is difficult to distinguish neighbor count once the aggregate binary trajectory becomes continuous ON saturation due to fewer dark intervals. Active electrochemical modulation provides orthogonal experimental handles, single-fluorophore ON fraction by positive potential amplitude, and ON/OFF durations by potential duty cycle and periods. With these flexible handles,we can actively modulate blinking to keep the trajectories within the informative region where dark gaps and ON-OFF transition edges are frequent. As to the result at high counts, several factors likely contribute to the undercounting (centered at 18.15 for *N*_true_ = 20). Near saturation, the additional frames across neighbor counts help distinguish less unlike low count region, leading to accommodation by slightly smaller candidate counts. Meanwhile, there is kinetic heterogeneity among the fluorophores in held-out pools, with the assumption of identical and independent molecular dynamics, some early bleached or non-activated fluorophores surely can pull the inference count a bit below the truth. In future, more complex potential modulation strategy adapting to the crowded counts like low positive duty cycle early and high during late acquisition time, as well as model considering heterogeneity may be a promising route to address high-count bias.

Finally, clarifying IDFHMM’s physical scope points clearly toward wide extensions for in situ biological nanoscopy. Assembling known-count composites as ground-truth with spatial restriction and 488 nm co-localization DNA-origami single dyes aims to isolate algorithmic counting performance from incomplete labeling stoichiometry and sub-10-nm dynamic coupling, which exactly obscure true exact truth in naturally biological complexes [5, 43]. To move from experimental composites to real biological assemblies, there are still two concrete aspects to improve. Firstly, a frame is integrated by a camera sensor, therefore two or more sub-threshold emission can sum to trigger frame ON, which never occurs in aggregate binary model. Because binary aggregate model is frame-level based on the calibrated probabilistic kernels, more strict with this situation. Even though this does not affect the conclusion, in-frame Monte-Carlo simulation of integration of all candidates emission time can be a good extension, which will surely takes foreseeable and immense computational pressure. Second, applying IDFHMM to real biological structures such as nuclear pore complexes [5] and membrane receptor nanoclusters can combine inferred counts with calibrated labeling efficiency to correct accuracy. More broadly, coupling active external modulation—electrochemical, optical, or chemical—with input-driven signal for counting establishes a general strategy for quantitative molecular imaging.

## 4 Methods

### Materials

Custom-designed DNA-origami nanorulers were supplied by GATTAquant GmbH (Munich, Germany). Each nanoruler had five spatially fluorophore-labeling regions arranged in an alternating pattern of Alexa Fluor 647 (AF647) and Alexa Fluor 488 (AF488), with a center-to-center spacing of 40 nm between adjacent regions. The three AF647-labeling regions each contained a single dye-binding site, whereas the two AF488-labeling regions each contained six dye-binding sites and served as fluorescence reference markers.

Phosphate-Buffered Saline (PBS, 10X) pH 7.4 and Tris (1 M) at pH 8.0, both were purchased from Thermo Fisher Scientific. Working buffer was prepared by diluting PBS stock solutions to 1X. Imaging buffer was 0.1M Tris with 10mM MgCl_2_, 10% glucose, 0.5 µg µL^*−*1^ glucose oxidase and 40 µg µL^*−*1^ catalase. And 50 µM cysteamine was added just before the experiments beginning. Indium tin oxide (ITO)-coated glass coverslips (sheet resistance: 8–12 Ω sq^*−*1^; dimensions: 22*×*22 mm) were bought from SPI Supplies. Lyophilized biotinylated bovine serum albumin and neutravidin were also purchased from Thermo Fisher Scientific. Labeling DNA-origami to glass for imaging was prepared strictly according to the GATTAquant instructions manual without any additional processing steps.

### Joint Imaging and Synchronized Trigger

The microscopy was Zeiss Elyra 7 equipped with a 63 *×*/1.46 NA oil-immersion objective under 640-nm TIRF illumination (512 *×* 512 pixels), coupled to a electrochemical workstation CHI660. A control board with STM32H743 core bought from Guangzhou Dayingshi Technology Co., Ltd. (Guangzhou, China) provided external input control and synchronized trigger signals to the microscope and electrochemical workstation. The electrochemical workstation provided external inlet. The microscopy used Zeiss Trigger Box to receive the trigger signal. Microscopy’s exposure time was 40ms with a fixed dead time for information processing approximately 2.888ms (dead time was independent from exposure time). The start key was on the control board and started the experiments by operator manually.

Sample focusing was performed exclusively using the AF488 reference channel?after which 488-nm laser was close before synchronized acquisition. Potentials of -1.0 and +0.3 V versus Ag/AgCl were applied with a 2-s period and a 20% positive-phase duty cycle. A silent time with initial *−*1V potential applied waits allowed after that we could record the start frame with first positive pulse applied. Imaging excitation power was 2 mW related to 1 a.u., set in Zen software. From each 10,000-frame acquisition, the initial 113 pre-modulation frames (4.8463 s) were removed, retaining 9,887 synchronized frames (424.034 s; Fig. S1).

For the independent dSTORM comparison, trajectories were acquired without an applied voltage at activation source powers of 0.25 mW. The 0.25 mW condition was shown in Fig. 4. These acquisitions formed source pools separate from the EC-STORM data.

Single-molecule localizations were extracted in ZEN (blue edition) using Gaussian peak fitting (9-pixel mask, peak-to-noise ratio threshold of 4, five-frame drift correction, and both multi-emitter fitting and temporal grouping disabled).

Experimental ROIs were selected based on the predefined spatial arrangement of fluorophore on the DNA origami. Isolated fluorescence spots lacking neighboring spots at the expected distances were excluded.

### Counting Settings and Benchmarks Analysis

IDFHMM used in this article had four-state dynamics model with seven rates here, which contained 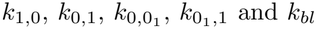 As to different input condition, we only made the 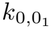 and 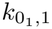 different due to the analysis of previous work [39]. This could make the model focus on the input-driven specific information, and take benefit to computation feasibility.

Kinetic rates were fitted by differential evolution from multi random starts, using 20000 Monte-Carlo paths per task and input-condition during optimization and 100000 for final evaluation. The ON-time threshold was 14.15304 ms here, false-positive probability was 0 and initial distribution was (0.01, 0.99, 0, 0). Even though there was synchronized trigger, but the hardware delay was also estimated using MLE as 119.24 ms for this work’s devices.

Benchmark for the input-marginalized control used the same calibrated kernels averaged with weights 0.8 and 0.2 for the negative- and positive-potential conditions. This control was distinct from the independently acquired and calibrated dSTORM comparison. Benchmarks for Naive event, Dark-time, [19], [29] and [42] were implemented based on their papers and workflows, with calibration and adaptations details in the Supplementary Information. Naive event counted by normalized ON-episode mean; Dark-time first merged events using input-specific 99th-percentile OFF-gap thresholds and then applied its own training normalization. Normal Hummer model was calibrated with monomers and OR-composited dimers and used MLE to count. Rollins part used a full-state, missed-event-corrected way to independently calibrates rates and count. Benchmark for [23] used a fixed four-state model with shared bleaching which was the same as IDFHMM to re-estimate kinetic parameters. We also took a generator-consistency correction and an equivalent initial-probability parameterization, while retaining the published localization-count recursion, independent-molecule convolution and uniform-prior MAP rule. This benchmark was based on their open source repository [44].

For intensity-based experimental benchmarks, SMPB step analysis was performed across *N*_true_ = 1–20 using quickPBSA [27], and Bayesian nonparametric intensity-trace counting was evaluated on the paired *N*_true_ = 20 composites (200 traces, 9887 frames) using the published FluorophoreCounter implementation [28, 45]. Both intensity benchmarks used single-molecule brightness and noise scales calibrated exclusively from the 81 training ROIs without access to ground-truth counts; input preprocessing, batch MCMC settings (40 batches of 5 traces, candidate upper limit 30, 10000 Gibbs sweeps with 5000 burn-in) and full summaries are detailed in the Supplementary Information.

All benchmarks used the same datasets as our work on both simulations and experimental data. The primary benchmark data at 20 a.u. excitation setting had 81 ROIs for calibration of rates and 95 ROIs as held-out source for counting. Simulations used 500 traces per true count, whereas experimental composites used 200 per count, each had 9887 frames similar to experimental data. Each composite combined distinct source traces by logical OR. Each original trace could be used in different composites.

Exact accuracy treated invalid returns as incorrect, whereas MAE calculated only from valid returns. Simulation accuracy used 95% Wilson intervals. Simulation MAE used 2000 trajectory-level bootstrap resamples, while experimental accuracy and MAE used 2000 held-out traces bootstrap resamples conditional on fixed kinetics parameters. The 2.5th and 97.5th percentiles of the bootstrap statistics defined the 95% intervals.

## Data Availability

The data of figures and tables has been uploaded directly as supportive material.

The raw dataset and software has been opened source at Zenodo (DOI: 10.5281/zenodo.24991349) [46].

## Acknowledgements

We gratefully acknowledge the technical assistant by the Katharina Gaus Light Microscopy Facility, University of New South Wales. J.J.G. acknowledges the Australian Research Council Discovery Grant Program (DP250101047) and a National Health and Medical Research Council Investigator Grant (GNT1196648).

