## Supplementary Information for "Counting spatially unresolved fluorophores by modeling potential-dependent blinking kinetics"


#### 1 Experimental acquisition and trajectory preprocessing

We have mentioned the main setting in the Methods. Here, we would perform additional setting and preprocessing details.

**Elyra 7 setting**. The objective lens is 63x, oil-immersion with 1.46 NA. Excitation was performed at a wavelength of 640 nm under total internal reflection fluorescence(TIRF) illumination. Images were acquired at a resolution of 512 x 512 pixels. Zen software edition is blue. SMLM analysis was performed using a Gaussian fitting model, with a peak mask size of 9 pixels and a peak intensity-to-noise threshold of 4. Inter-frame drift correction was enabled with a correction length of 5 frames. Overlapping-molecule fitting and inter-frame localization grouping were disabled. Only the molecular localization statistics table was exported for counting analysis.

**ROI marking strategy and data extraction.** A highly conservative strategy was adopted for individual fluorophore identification and annotation. Using our custom-developed annotation tool built with napari [1], all localization coordinates were displayed on a canvas matching the dimensions of the raw images. Individual fluorophores were then manually marked using a polygon selection tool. The DNA-origami samples were designed with an inter-fluorophore spacing of 80 nm between AF647 labels, which is larger than the spatial resolution achievable by SMLM. This predefined spatial arrangement allowed us to reliably identify groups of two or three fluorophores exhibiting the expected inter-fluorophore distances. A separate ROI was manually defined for each identified fluorophore. To ensure high-confident data, any spatially overlapping localization clusters were excluded. Isolated clusters that could not be validated against the predefined spatial constraints were also rejected. Then we can use the coordinates of the ROI to extract continuous-frame intensity and binary traces from the localization table. We merge the points within individual cluster directly without further processing because we have already acquired them through SMLM function of Zen software.

**Electrochemistry modulation signal alignment** Because there is dead time before rectangle wave potential applied, we need to consider the exact frame and delay. During the initial dead time, a negative potential was continuously applied, followed by the first positive-potential pulse. The original acquisition consisted of 10,000 frames, of which the first 113 frames, corresponding to 4.8463 s, were manually removed (Supplementary Fig. 1).

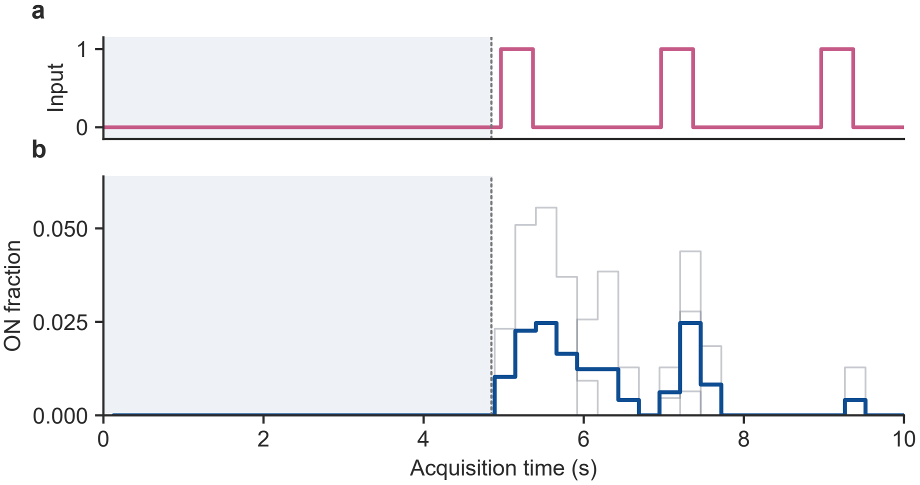


**Supplementary Fig. 1**: **Removal of the acquisition-start interval.** **a,** Reconstructed input during the first 10 s; 0 and 1 denote $-1.0$ and $+0.3$ V. **b,** ON fractions in six-frame bins. Blue, pooled mean of 81 calibration traces; grey, three acquisitions. Shading marks the discarded 113 frames (4.8463 s).

Subsequently, maximum likelihood estimation (MLE) was applied to single-molecule fluorescence trajectories to refine the temporal alignment, yielding an estimated residual delay of 119.24 ms (Supplementary Fig. 2).

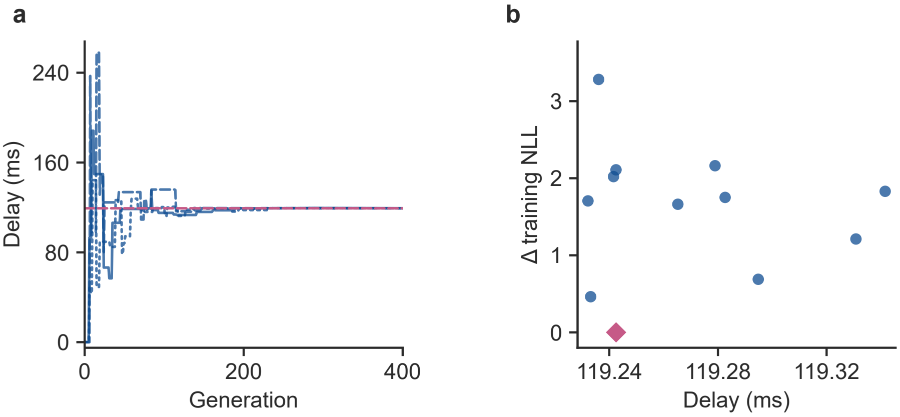


**Supplementary Fig. 2**: **Estimation of the residual input delay.** **a,** Best-candidate delay across three optimization restarts; dashed line, selected delay. **b,** Relative training negative log-likelihood (NLL) for 12 jointly fitted finalists independently re-evaluated at higher Monte Carlo sampling. Magenta marks the selected fit (119.24 ms; 81 calibration traces).

Based on the rest frames and delay, we adjusted the waveform and achieve more accurate synchronization with the fluorescence measurements. This temporally aligned signal was used as the input-control signal for IDFHMM analysis (Supplementary Fig. 3).

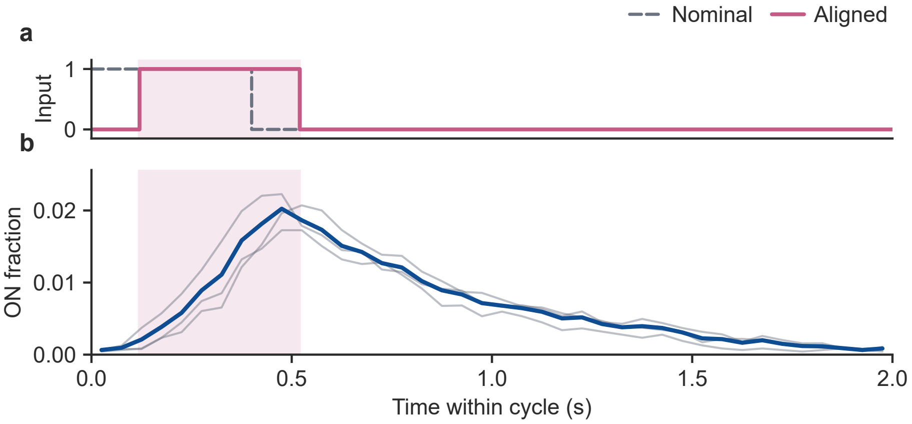


**Supplementary Fig. 3**: **Input timing after delay calibration.** **a,** Nominal (grey) and aligned (magenta) inputs within a 2-s cycle. **b,** Cycle-resolved ON fractions in 50-ms bins: pooled mean of 81 calibration traces (blue) and three acquisition means (grey). Shading denotes the aligned high-potential interval (+0.3 V).

### 2 Single-fluorophore model, joint kernels and calibration

We define the single-fluorophore dynamics, the joint transition-observation kernel and the calibration procedure.

Conditional on the known input sequence, each fluorophore follows a continuous-time Markov chain on $\mathcal{S} = \{0, 0_1, 1, 2\}$, ordered as $(0, 0_1, 1, 2)$. All fluorophores share the same transition and observation rules and evolve independently conditional on the input and model parameters. The total number $N$ remains fixed during the analyzed interval; molecules do not enter or leave the ROI through motion, binding or dissociation. Bleached fluorophores remain included in $N$ and occupy the absorbing state. The binary observation depends on the accumulated emissive residence time, rather than on the frame boundary state. After estimation, kinetic parameters are fixed for counting by MLE.

#### 2.1 Joint transition–observation kernels

The four states represent a short-lived dark state $0$, a long-lived dark state $0_1$, an emissive state $1$ and an absorbing bleached state $2$. The rapid excitation–emission cycle is coarse-grained into the emissive state; the fitted states are not assigned one-to-one to independently resolved microscopic energy levels.

We index frames by $t = 0, \ldots, T - 1$ and denote the hidden state at the start of frame $t$ by $Z_t$. The single-fluorophore observation is $y_t \in \{0, 1\}$ and the frame input is $u_t \in \{0, 1\}$. The kinetic parameters are $\theta$, with calibrated values $\widehat{\theta}$. The exposure is $t_{\text{frame}} = 40\,\text{ms}$ and the camera dead time is $t_{\text{delay}} = 2.888\,\text{ms}$, giving $\Delta t = t_{\text{frame}} + t_{\text{delay}} = 42.888\,\text{ms}$. We use $d$ for the residual input offset and $\tau$ for a random waiting time. The ON-time threshold is $\delta$ and $M$ is the Monte Carlo path count per simulated initial state and input condition. We assume $0 < \delta \leq t_{\text{eff}} = \Delta t$. With zero false-positive probability, a bleached fluorophore therefore produces only an OFF observation.

For a fixed frame input, the joint kernel is

$$\mathcal{K}(i, j, k, u) = \Pr(y_t = k, Z_{t+1} = j \mid Z_t = i, u_t = u, \theta), \qquad i, j \in \mathcal{S}, \quad k \in \{0, 1\}.$$

Its dependence on $\theta$ and the fixed observation settings is implicit. Each kernel is calculated for a fixed frame input $u$. The hidden state evolves throughout $\Delta t$, whereas emissive time is accumulated only during $t_{\text{frame}}$. In this effective-frame implementation, hidden-state evolution and emissive residence are both evaluated over $t_{\text{eff}} = \Delta t = 42.888\,\text{ms}$. Let $Z^{[t]}(s)$ denote the hidden state at elapsed time $s$ within frame $t$, with $Z^{[t]}(0) = Z_t$. Then

$$T_{\text{ON},t}^{\text{eff}} = \int_0^{t_{\text{eff}}} \mathbf{1}\{Z^{[t]}(s) = 1\}\,\mathrm{d}s, \qquad y_t = \mathbf{1}\{T_{\text{ON},t}^{\text{eff}} \geq \delta\}.$$

This is an effective-frame approximation; it does not separately exclude the camera dead time from the accumulated emissive residence. Let $s_t$ be the start time of a retained frame relative to the cropped sequence. The frame input is assigned at the exposure midpoint:

$$u_t(d) = \mathbf{1}\{\mathrm{mod}(s_t + 0.020\,\mathrm{s} - d,\, 2.0\,\mathrm{s}) < 0.4\,\mathrm{s}\}\,.$$

A positive $d$ denotes a later arrival of the high-potential pulse. The assigned input is held fixed during kernel evaluation, including frames that straddle a potential transition. Because $d$ enters the likelihood through $u_{0:T-1}(d)$, offsets producing the same input sequence have identical likelihoods at fixed rates. The reported offset is a representative alignment coordinate under this approximation; its decimal precision does not quantify timing uncertainty.

For compactness, write $a_u = k_{0,0_1}(u)$, $b = k_{0,1}$, $c_u = k_{0_1,1}(u)$, $e = k_{1,0}$ and $\mu = k_{\mathrm{bl}}$. In the state order $(0, 0_1, 1, 2)$, the row-oriented generator is

$$Q^{(u)} = \begin{pmatrix} -(a_u + b + \mu) & a_u & b & \mu \\ 0 & -(c_u + \mu) & c_u & \mu \\ e & 0 & -(e + \mu) & \mu \\ 0 & 0 & 0 & 0 \end{pmatrix}.$$

Only $a_u$ and $c_u$ depend on the input. The seven free rates are $(a_0, c_0, a_1, c_1, b, e, \mu)$, all in $\mathrm{s}^{-1}$. The bleaching rate $\mu$ is shared across all three unbleached states and both input conditions. The common bleaching rate is a constraint of the fitted effective model; it does not establish identical microscopic bleaching mechanisms in the three unbleached states. The departure rate is

$$k_{i,\mathrm{dep}}(u) = \sum_{j \neq i} k_{i,j}(u). \tag{1}$$

For a non-absorbing state, the waiting-time density and jump destination probabilities are

$$\begin{aligned} p(\tau \mid Z = i, u) &= k_{i,\mathrm{dep}}(u) e^{-k_{i,\mathrm{dep}}(u)\tau}, \qquad \tau \geq 0, \\ \Pr(Z_{\mathrm{next}} = j \mid Z = i, u) &= \frac{k_{i,j}(u)}{k_{i,\mathrm{dep}}(u)}, \qquad j \neq i. \end{aligned} \tag{2}$$

The absorbing bleached state has zero departure rate. Algorithm 1 gives the effective-frame simulation with the saved jump cap $J_{\mathrm{max}} = 3$. Once this cap is reached, the current state is held to the end of the interval and its remaining emissive residence is included. The jump cap is a separate numerical approximation from finite Monte Carlo sampling.

For each input, define the two observation slices by

$$[\mathcal{K}_k^{(u)}]_{ij} = \mathcal{K}(i, j, k, u), \qquad k \in \{0, 1\}. \tag{3}$$

**Algorithm 1** Effective-frame simulation with a jump cap

**Require:** $\theta, i, u, t_{\text{eff}}, \delta, J_{\max}$
**Ensure:** Frame-end state and binary observation

**function** SIMULATEFRAME($\theta, i, u, t_{\text{eff}}, \delta, J_{\max}$)
  $s \leftarrow 0$, $T_{\text{ON}} \leftarrow 0$, $z \leftarrow i$, $J \leftarrow 0$
  **while** $s < t_{\text{eff}}$ **do**
    **if** $J \geq J_{\max}$ **then**
      $T_{\text{ON}} \leftarrow T_{\text{ON}} + \mathbf{1}\{z = 1\}(t_{\text{eff}} - s)$
      **break**
    **end if**
    $r \leftarrow k_{z,\text{dep}}(u)$
    **if** $r = 0$ **then**
      $\tau \leftarrow +\infty$
    **else**
      Draw $\xi \sim \text{Uniform}(0, 1)$
      $\tau \leftarrow -\log(\xi)/r$
    **end if**
    $h \leftarrow \min(\tau, t_{\text{eff}} - s)$
    $T_{\text{ON}} \leftarrow T_{\text{ON}} + \mathbf{1}\{z = 1\}h$
    $s \leftarrow s + h$
    **if** $s < t_{\text{eff}}$ **then**
      Draw $j \neq z$ with probabilities $k_{z,j}(u)/r$
      $z \leftarrow j$, $J \leftarrow J + 1$
    **end if**
  **end while**
  **return** $(z, \mathbf{1}\{T_{\text{ON}} \geq \delta\})$
**end function**

The slices are joint probabilities and are not normalized separately:

$$\sum_{j} \sum_{k=0}^{1} \mathcal{K}(i, j, k, u) = 1.$$

Algorithm 2 simulates the three transient initial states; the bleached-state OFF self-loop is assigned analytically. The false-positive probability is set to zero in the present analysis. An estimated zero can arise either from a structurally impossible event or from an event not observed in the finite Monte Carlo sample. The aggregate builder retains all positive entries of the supplied estimated kernels, without further probability-threshold pruning.

**Algorithm 2** Monte Carlo estimation of the single-fluorophore joint kernel

**Require:** $M, \theta, \mathcal{U}, t_{\mathrm{eff}}, \delta, J_{\max}$

**for all** $u \in \mathcal{U}$ **do**<br>
 $\mathcal{K}(i, j, k, u) \leftarrow 0$ for all $i, j, k$<br>
 **for all** $i \in \{0, 0_1, 1\}$ **do**<br>
  $C(j, k) \leftarrow 0$ for all $j, k$<br>
  **for** $m = 1, \ldots, M$ **do**<br>
   $(j, k) \leftarrow \text{SimulateFrame}(\theta, i, u, t_{\mathrm{eff}}, \delta, J_{\max})$<br>
   $C(j, k) \leftarrow C(j, k) + 1$<br>
  **end for**<br>
  $\mathcal{K}(i, j, k, u) \leftarrow C(j, k)/M$ for all $j, k$<br>
 **end for**<br>
 $\mathcal{K}(2, 2, 0, u) \leftarrow 1$<br>
**end for**<br>
**return** $\mathcal{K}$

For an observed single-molecule trace $y_{0:T-1}$ and known input sequence $u_{0:T-1}$, define the unnormalized forward mass

$$a_t(i) = \Pr(y_{0:t-1}, Z_t = i \mid u_{0:T-1}, \theta, \boldsymbol{\pi}), \qquad a_0(i) = \pi_i. \tag{4}$$

Here $\boldsymbol{\pi} = (\pi_0, \pi_{0_1}, \pi_1, \pi_2)$ is the single-molecule initial distribution, and the observation prefix is empty when $t = 0$. The joint kernel gives

$$\begin{aligned}
a_{t+1}(j) &= \sum_{i \in \mathcal{S}} \Pr(y_{0:t-1}, Z_t = i \mid u_{0:T-1}, \theta, \boldsymbol{\pi}) \\
&\qquad \times \Pr(y_t, Z_{t+1} = j \mid Z_t = i, u_t, \theta) \\
&= \sum_{i \in \mathcal{S}} a_t(i) \mathcal{K}(i, j, y_t, u_t).
\end{aligned} \tag{5}$$

The corresponding single-molecule log-likelihood is

$$\ell_{\mathrm{sm}}(\theta) = \log \Pr(y_{0:T-1} \mid u_{0:T-1}, \theta, \boldsymbol{\pi}) = \log \left( \sum_{i \in \mathcal{S}} a_T(i) \right). \tag{6}$$

The symbol $a_t$ denotes an unnormalized forward mass. The normalized aggregate forward vector $\boldsymbol{\alpha}_t$ is defined below, as in the main text.

#### 2.2 Joint kinetic and timing calibration

The seven log-rates and the shared timing offset $d$ are fitted jointly:

$$\ell_{\mathrm{cal}}(\theta, d) = \sum_{r=1}^{R} \ell_{\mathrm{sm}}\big(\theta; u^{(r)}(d), y^{(r)}\big).$$

The calibration uses $R = 81$ traces. The held-out traces do not enter parameter fitting or finalist selection. A fixed common random-number stream is used during optimization; finalist evaluation uses an independent stream with more paths.

**Algorithm 3** Joint calibration and independent finalist re-ranking

**Require:** Calibration observations, frame timestamps, waveform and bounds<br>
**Require:** Fixed $\boldsymbol{\pi}, t_{\mathrm{eff}}, \delta, J_{\max}$

- Initialize three populations of 96 candidates in log-rate and delay coordinates
- **for all** $h \in \{1, 2, 3\}$ **do**
  - Evaluate the initial population using $\ell_{\mathrm{cal}}$, $M$ and seed
  - **for** $g = 1, \ldots, 400$ **do**
    - Generate DE/rand/1/bin trials with deferred updates
    - **for all** candidate pairs $(\theta, d)$ **do**
      - Construct $u^{(r)}(d)$ at exposure midpoints
      - Estimate $\mathcal{K}$ with $M$, seed
      - Evaluate $\ell_{\mathrm{cal}}(\theta, d)$ by scaled recursion
    - **end for**
    - Accept trials after completing the generation
  - **end for**
  - Retain four finalists from restart $h$
- **end for**
- **for all** the 12 retained finalists **do**
  - Re-estimate $\mathcal{K}$ with different $M$ and seed; recompute training likelihood
- **end for**
- Select $(\widehat{\theta}, \widehat{d})$ with the highest re-evaluated training likelihood and freeze its kernel
- **return** $(\widehat{\theta}, \widehat{d}, \mathcal{K})$

#### 2.3 Calibration settings and frozen parameters

The calibrated rates, in $s^{-1}$, are:

| Rate ($s^{-1}$) | $u = 0$ ($-1.0$ V) | $u = 1$ ($+0.3$ V) |
| --- | ---: | ---: |
| $k_{0,0_1}$ | 12.241596 | 20.197688 |
| $k_{0_1,1}$ | 0.0027724106 | 0.093563565 |
| $k_{0,1}$ | 13.849338 | shared |
| $k_{1,0}$ | 5.1089350 | shared |
| $k_{\mathrm{bl}}$ | 0.00087340609 | shared |

The fixed initial distribution is $\boldsymbol{\pi} = (0.01, 0.99, 0, 0)$ in the order $(0, 0_1, 1, 2)$. The ON-time threshold is $\delta = 14.15304$ ms, the false-positive probability is zero, and $J_{\max} = 3$. The selected alignment offset is approximately $\widehat{d} = 119.24$ ms under the midpoint input assignment. The saved effective interval is $t_{\mathrm{eff}} = 42.888$ ms; the distinction from a separately modeled exposure and dead time is specified above. We chose differential evolution algorithm for optimization, keep the seed identified for Monte-Carlo simulation in each frame avoiding noise from simulation seed.

### 3 Derivation of the aggregate count-state likelihood

We retain the conditionally independent, identical-fluorophore model defined above. For a candidate count $N$, the aggregate observation is

$$\mathcal{O}_t = \bigvee_{m=1}^{N} y_t^{(m)}, \qquad t = 0, \ldots, T-1. \tag{7}$$

The observation state is denoted by $Y_t \in \{0, 1\}$. Multiple fluorophores may be observed ON in the same frame. For the experimental composites, this OR rule is the data-construction rule. And the real samples with known-count dyes labeled trace may perform difference which can be validated in the future work.

The count vector is $\mathbf{n}_t = (n_{t,0}, n_{t,0_1}, n_{t,1}, n_{t,2})$, with $\sum_i n_{t,i} = N$, and

$$\mathcal{S}_N = \{\mathbf{n} \in \mathbb{Z}_{\geq 0}^4 : \sum_i n_i = N\}, \qquad |\mathcal{S}_N| = \binom{N+3}{3}.$$

The state-space size counts weak compositions of $N$ into four parts. This representation follows the aggregate Markov counting framework used in the main text [2]. For fixed $\widehat{\theta}$, the aggregate joint kernel is

$$K_y(\mathbf{n}, \mathbf{n}'; u, N, \widehat{\theta}) = \Pr(\mathcal{O}_t = y, \mathbf{n}_{t+1} = \mathbf{n}' \mid \mathbf{n}_t = \mathbf{n}, u_t = u, N, \widehat{\theta}). \tag{8}$$

The initial distribution enters the forward initialization, not this conditional one-step kernel.

Define the unnormalized aggregate forward mass $a_t^{(N)}(\mathbf{n}) = \Pr(Y_{0:t-1}, \mathbf{n}_t = \mathbf{n} \mid u_{0:T-1}, N, \widehat{\theta}, \boldsymbol{\pi})$. It satisfies

$$\begin{aligned} a_0^{(N)}(\mathbf{n}) &= \frac{N!}{\prod_{i \in \mathcal{S}} n_i!} \prod_{i \in \mathcal{S}} \pi_i^{n_i}, \\ a_{t+1}^{(N)}(\mathbf{n}') &= \sum_{\mathbf{n} \in \mathcal{S}_N} a_t^{(N)}(\mathbf{n}) K_{Y_t}(\mathbf{n}, \mathbf{n}'; u_t, N, \widehat{\theta}). \end{aligned} \tag{9}$$

The initial count distribution is thus induced by $N$ independent draws from $\boldsymbol{\pi}$, rather than chosen independently of the single-molecule initialization.

Let $\mathbf{P}^{(u)} = \mathcal{K}_0^{(u)} + \mathcal{K}_1^{(u)}$ and consider $A = \mathbf{P}^{(u)}$ or $A = \mathcal{K}_0^{(u)}$. For $q$ independent fluorophores initially in state $i$, the destination counts $\mathbf{h}$ have weights

$$\phi_{i,q}^A(\mathbf{h}) = \frac{q!}{\prod_{j \in \mathcal{S}} h_j!} \prod_{j \in \mathcal{S}} A_{ij}^{h_j}, \qquad \mathbf{h} \in \mathcal{C}_q = \left\{ \mathbf{h} \in \mathbb{Z}_{\geq 0}^4 : \sum_{j \in \mathcal{S}} h_j = q \right\}. \tag{10}$$

The multinomial coefficient already counts assignments of molecular labels to destinations; no additional factor $N!$ is introduced later. For $A = \mathbf{P}^{(u)}$, these weights are multinomial probabilities. For $A = \mathcal{K}_0^{(u)}$, they are joint masses for destination counts and all-zero single-fluorophore observations. The OFF slice is not normalized separately. We use $0^0 = 1$ when the corresponding count is zero. Independence between the four source-state groups gives the convolution

$$T_A(\mathbf{n}, \mathbf{n}') = \sum_{\substack{\mathbf{h}_i \in \mathcal{C}_{n_i}\ (i \in \mathcal{S}) \\ \sum_i \mathbf{h}_i = \mathbf{n}'}} \prod_{i \in \mathcal{S}} \phi^A_{i,n_i}(\mathbf{h}_i).$$

Equivalently, multiplication of their probability-generating polynomials gives

$$G_A(\mathbf{z} \mid \mathbf{n}) = \prod_i \left( \sum_j A_{ij} z_j \right)^{n_i}, \qquad T_A(\mathbf{n}, \mathbf{n}') = \left[ \prod_j z_j^{n'_j} \right] G_A(\mathbf{z} \mid \mathbf{n}).$$

$$\begin{aligned} K_P(\mathbf{n}, \mathbf{n}') &= T_{\mathbf{P}^{(u)}}(\mathbf{n}, \mathbf{n}'), \\ K_0(\mathbf{n}, \mathbf{n}') &= T_{\mathcal{K}_0^{(u)}}(\mathbf{n}, \mathbf{n}'), \\ K_1(\mathbf{n}, \mathbf{n}') &= K_P(\mathbf{n}, \mathbf{n}') - K_0(\mathbf{n}, \mathbf{n}'). \end{aligned} \tag{11}$$

The arguments $(u, N, \widehat{\theta})$ of $K_y$ are suppressed here. Square brackets extract the indicated monomial coefficient. The event $\mathcal{O}_t = 0$ requires every single-fluorophore observation to be zero; it does not require all molecules to occupy a dark state at a frame boundary. The complement therefore includes all combinations with one or more ON observations, without enumerating them separately. Algorithm 4 evaluates these coefficients by row-wise convolution.

**Algorithm 4** Reference coefficient extraction with optional row caching

**Require:** $A, \mathbf{n} \in \mathcal{S}_N, N$; optional precomputed row table $R_A$

**function** CoeffRow($A, \mathbf{n}, N, R_A$)
- $F \leftarrow \{(0, 0, 0) : 1\}$
- **for all** $i \in \mathcal{S}$ **do**
  - $G \leftarrow$ an empty map with default zero
  - Let $L$ contain positive $(\overline{\mathbf{h}}, \phi^A_{i,n_i}(\mathbf{h}))$, from $R_A[i, n_i]$ if supplied, otherwise computed from Eq. 10
  - **for all** $\mathbf{v} \in \text{supp}(F)$ **do**
    - **for all** $(\overline{\mathbf{h}}, w) \in L$ **do**
      - $G(\mathbf{v} + \overline{\mathbf{h}}) \leftarrow G(\mathbf{v} + \overline{\mathbf{h}}) + F(\mathbf{v})w$
    - **end for**
  - **end for**
  - $F \leftarrow G$
- **end for**
- For each final $\overline{\mathbf{n}}'$, recover $n'_2 = N - n'_0 - n'_{0_1} - n'_1$
- **return** $F$

**end function**

Only the first three destination counts are stored during convolution: $\overline{\mathbf{h}} = (h_0, h_{0_1}, h_1)$. The omitted count is recovered only after all source states have been processed. Here $\mathrm{supp}(F) = \{\mathbf{v} : F(\mathbf{v}) > 0\}$. The sparse implementation uses the same routine with cached row weights.

The aggregate likelihood is obtained from Eq. 9, and the maximum-likelihood count is

$$\ell(N) = \log \Pr(Y_{0:T-1} \mid u_{0:T-1}, N, \widehat{\theta}, \boldsymbol{\pi}) = \log \sum_{\mathbf{n} \in \mathcal{S}_N} a_T^{(N)}(\mathbf{n}), \qquad \widehat{N} = \underset{N \in \mathcal{N}}{\arg\max}\, \ell(N),$$

The candidate set specifies whether $N = 0$ is included. Exact ties are resolved by selecting the smaller candidate count. If no candidate has a finite likelihood, no valid count is returned. Boundary-hitting estimates are identified separately. All likelihoods are conditional on the frozen calibration and observation settings; uncertainty in kinetic calibration is not propagated by this likelihood scan. The bootstrap scope is specified in Methods.

### 4 Sparse implementation and numerical validation

#### 4.1 Indexing, cached weights and sparse assembly

The sparse representation evaluates the count-state coefficients derived above without changing the aggregate OR observation model. Only $\overline{\mathbf{n}} = (n_0, n_{0_1}, n_1)$ is stored; the bleached count is recovered as $n_2 = N - n_0 - n_{0_1} - n_1$. For each input and each $q = 0, \ldots, N$, positive row outcomes $\phi_{i,q}^{A}$ are precomputed for $A \in \{\mathbf{P}^{(u)}, \mathcal{K}_0^{(u)}\}$. Factorials are evaluated from a cached table of $\log(q!)$. Irreversible bleaching implies $K_y(\mathbf{n}, \mathbf{n}') = 0$ whenever $n_2' < n_2$. The construction retains all positive entries permitted by the supplied estimated kernels. Structural zeros must be distinguished from zeros caused by finite Monte Carlo sampling; no additional probability cutoff is used to create sparsity.

The deterministic enumeration

$$\begin{aligned} n_0 &= 0, \ldots, N, & n_{0_1} &= 0, \ldots, N - n_0, \\ n_1 &= 0, \ldots, N - n_0 - n_{0_1}, & n_2 &= N - n_0 - n_{0_1} - n_1 \end{aligned}$$

defines $\mathrm{idx} : \mathcal{S}_N \to \{0, \ldots, |\mathcal{S}_N| - 1\}$. With source states in rows and destination states in columns,

$$[\mathbf{K}_y^{(u,N)}]_{r,s} = K_y(\mathbf{n}^{(r)}, \mathbf{n}^{(s)}; u, N, \widehat{\theta}), \qquad y \in \{0, 1\}.$$

The complement relation in Eq. 11 gives $\mathbf{K}_1^{(u,N)} = \mathbf{K}_P^{(u,N)} - \mathbf{K}_0^{(u,N)}$.

All probabilities and forward calculations use double precision. For the subtraction $\mathbf{K}_1 = \mathbf{K}_P - \mathbf{K}_0$, an entry below $-\varepsilon_-$, with $\varepsilon_- = 10^{-12}$, is treated as an inconsistency and raises an error. Entries in $[-\varepsilon_-, 0)$ are set to zero; all positive entries are retained. The OFF and ON slices are not separately re-normalized.

For each source row, destination indices and positive masses are appended directly to CSR arrays `indices` and `data`; `indptr` records the row boundaries and column indices are sorted. Row $r$ occupies entries $q = \texttt{indptr}[r], \ldots, \texttt{indptr}[r+1] - 1$. An equivalent COO-to-CSR assembly may be used in a reference implementation, but is not required by the probability calculation. The non-negativity tolerance is distinct from the $10^{-10}$ row-mass and backend-consistency checks described below.

For likelihood evaluation, the initial normalized aggregate vector is

$$[\boldsymbol{\alpha}_0]_{\mathrm{idx}(\mathbf{n})} = a_0^{(N)}(\mathbf{n}) = \frac{N!}{n_0!\, n_{0_1}!\, n_1!\, n_2!} \pi_0^{n_0} \pi_{0_1}^{n_{0_1}} \pi_1^{n_1} \pi_2^{n_2}.$$

#### 4.2 Scaled forward likelihood

The normalized initial column vector is $[\boldsymbol{\alpha}_0]_{\mathrm{idx}(\mathbf{n})} = a_0^{(N)}(\mathbf{n})$, using Eq. 9. For frame $t$, compute

$$\begin{aligned}
\widetilde{\boldsymbol{\alpha}}_{t+1} &= \left(\mathbf{K}_{Y_t}^{(u_t,N)}\right)^{\top} \boldsymbol{\alpha}_t, \\
c_t &= \mathbf{1}^{\top} \widetilde{\boldsymbol{\alpha}}_{t+1}, \qquad \boldsymbol{\alpha}_{t+1} = \widetilde{\boldsymbol{\alpha}}_{t+1}/c_t.
\end{aligned}$$

The transpose follows from the row-source, column-destination convention. For positive finite scale factors,

$$[\boldsymbol{\alpha}_t]_{\mathrm{idx}(\mathbf{n})} = \frac{a_t^{(N)}(\mathbf{n})}{\prod_{s=0}^{t-1} c_s}, \qquad \Pr(Y_{0:T-1} \mid u, N, \widehat{\theta}, \boldsymbol{\pi}) = \prod_{t=0}^{T-1} c_t.$$

Thus $\ell(N) = \sum_{t=0}^{T-1} \log c_t$. The empty product at $t = 0$ equals one. This scaling avoids underflow and gives the same likelihood as the unnormalized recursion. Exactness here is conditional on the supplied single-fluorophore kernels; it does not remove their simulation approximations.

**Algorithm 5** Sparse assembly using cached coefficient extraction

**Require:** $\mathcal{K}, \mathcal{U}, N$
**Ensure:** Indexed matrices $\mathbf{K}_P, \mathbf{K}_0, \mathbf{K}_1$ for each input

- Enumerate $\mathcal{S}_N$ and construct idx
- Cache $\log(q!)$ for $q = 0, \ldots, N$
- **for all** $u \in \mathcal{U}$ **do**
  - $\mathbf{P}^{(u)} \leftarrow \mathcal{K}_0^{(u)} + \mathcal{K}_1^{(u)}$
  - **for all** $A \in \{\mathbf{P}^{(u)}, \mathcal{K}_0^{(u)}\}$ **do**
    - Cache all positive row outcomes in $R_A[i, q]$
    - $\texttt{data}, \texttt{indices} \leftarrow$ empty lists
    - $\texttt{indptr} \leftarrow [0]$
    - **for all** $\mathbf{n} \in \mathcal{S}_N$ in index order **do**
      - $F \leftarrow \textsc{CoeffRow}(A, \mathbf{n}, N, R_A)$
      - **for all** $(\overline{\mathbf{n}}', w) \in F$ with $w > 0$, sorted by destination index **do**
        - $n'_2 \leftarrow N - n'_0 - n'_{0_1} - n'_1$
        - Append $\mathrm{idx}(\mathbf{n}')$ to `indices` and $w$ to `data`
      - **end for**
      - Append the current `data` length to `indptr`
    - **end for**
    - $\mathbf{T}_A \leftarrow \mathrm{CSR}(\texttt{data}, \texttt{indices}, \texttt{indptr})$
  - **end for**
  - $\mathbf{K}_P^{(u,N)} \leftarrow \mathbf{T}_{\mathbf{P}^{(u)}}$, $\mathbf{K}_0^{(u,N)} \leftarrow \mathbf{T}_{\mathcal{K}_0^{(u)}}$
  - $\mathbf{K}_1^{(u,N)} \leftarrow \mathrm{clean}_{10^{-12}}(\mathbf{K}_P^{(u,N)} - \mathbf{K}_0^{(u,N)})$
  - Check joint row mass with tolerance $10^{-10}$
- **end for**
- **return** $\{\mathbf{K}_P^{(u,N)}, \mathbf{K}_0^{(u,N)}, \mathbf{K}_1^{(u,N)}\}_{u \in \mathcal{U}}$, idx

**Algorithm 6** Scaled sparse forward evaluation with validity checks

**Require:** $\mathbf{K}_0, \mathbf{K}_1, \mathrm{idx}, \boldsymbol{\pi}, N, Y, u$

Initialize $\boldsymbol{\alpha}$ from Eq. 9 in index order<br>
$\ell \leftarrow 0$<br>
**for** $t = 0, \ldots, T-1$ **do**<br>
    $\widetilde{\boldsymbol{\alpha}} \leftarrow (\mathbf{K}_{Y_t}^{(u_t,N)})^\top \boldsymbol{\alpha}$<br>
    $c \leftarrow \mathbf{1}^\top \widetilde{\boldsymbol{\alpha}}$<br>
    **if** $c$ is nonfinite or $c < 0$ **then**<br>
        **return** `NUMERICAL_FAILURE`<br>
    **end if**<br>
    **if** $c = 0$ **then**<br>
        **return** $-\infty$<br>
    **end if**<br>
    $\ell \leftarrow \ell + \log c$<br>
    $\boldsymbol{\alpha} \leftarrow \widetilde{\boldsymbol{\alpha}}/c$<br>
**end for**<br>
**return** $\ell$

#### 4.3 Reuse and computational cost

Algorithm 5 decouples coefficient construction from trajectory evaluation by Algorithm 6. Reuse requires the same candidate $N$, single-fluorophore kernels, input values and observation settings. A different $N$ requires a different aggregate kernel; a common initial distribution is additionally required to reuse the cached initialization. For one frame, sparse propagation costs $O(\mathrm{nnz}(\mathbf{K}_{Y_t}^{(u_t,N)}))$ plus $O(|\mathcal{S}_N|)$ for scaling the vector. The sequence cost is the sum of these costs over frames. The $O(N^3)$ count-state size does not imply that kernel construction or storage also scales as $O(N^3)$. Kernel construction is performed for each candidate count and can be amortized across ROIs sharing that kernel. The reported recurrence timings exclude construction and do not measure end-to-end inference time.

The $N = 100$ points in Fig. 2d of the main text are power-law projections from lower-count measurements and were not executed. Any full-trajectory time obtained by multiplying a per-frame rate by 9,887 is an equivalent-time extrapolation, not a measured full-trajectory wall-clock time.

As to the construction cost, we achieved a version using PyTorch [3] in AMD 7800XT personal platform and give examples of both construction and recurrence time in Supplementary Fig. 4.

The kernel dimension is $|\mathcal{S}_N| = \binom{N+3}{3}$. These archived measurements use the earlier fitted four-state model and FP64 arithmetic, with a single-threaded CPU forward reference. Small-kernel timings measure in-memory construction; the large-kernel GPU timings additionally include complete cache writing. Forward timings exclude kernel preparation and transfers. Dividing these timings by 256 trajectories and the measured sequence length (256 frames for $N = 4, 8, 12$; 128 frames for $N = 20, 30, 40$) gives an amortized cost per trajectory and frame, rather than the latency of an isolated single-trajectory step.

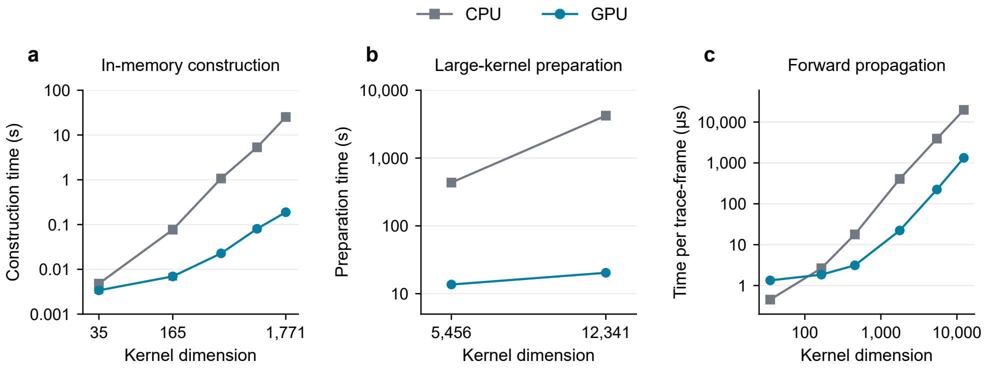


**Supplementary Fig. 4**: **CPU and GPU computational cost across kernel dimensions.** **a,** In-memory kernel construction for $N = 4, 8, 12, 16, 20$. **b,** Historical CPU construction and streamed GPU construction including cache writing for $N = 30, 40$ (one timing each). **c,** Amortized forward time per trajectory and frame using cached CSR kernels (256 trajectories). Points and error bars show medians and ranges: three timings per point, except two at $N = 16$ and one at $N = 20$ in **a**.

### 5 Implementation and calibration of comparison methods

#### 5.1 Comparison design and calibration

All binary methods evaluate the same sequences, and dSTORM is independent experiment using IDFHMM without input signal to achieve the counting work. Kinetic parameters estimation data is different from the count data, keeping independent. Experimental composites are formed by logic-OR of distinct held-out ROI traces, selected in a balanced order, which can recur between composites.

IDFHMM, the averaged-kernel control, Hummer and Rollins use fixed integer grids; ratio-based estimators and SMPB use output clipping, whereas Patel uses an observation-dependent search interval, and FluorophoreCounter [4] samples below a fixed load cap (30) with post-burn-in MAP selection. Benchmark analyses used SciPy [5] for numerical optimization and probability calculations. Numerical settings, software versions and fitted parameter files are recorded in the accompanying code and run configurations. dSTORM uses the same workflow as IDFHMM, whose input-signal is zero, thereby only one set of kinetic parameters applies to it.

#### 5.2 Averaged-kernel control

The time-homogeneous control averages the single-fluorophore joint slices using the waveform duty fractions $\rho_u$:

$$\overline{\mathcal{K}}_k = \sum_{u \in \{0,1\}} \rho_u \mathcal{K}_k^{(u)}, \qquad \sum_u \rho_u = 1.$$

The averaged slices are then aggregated and used at every frame, with the same initial distribution and likelihood recursion as IDFHMM and no separate kinetic refit. This removes the recorded input sequence from inference to investigate the effect on counting performance from input signal.

#### 5.3 Naive event and Dark-time estimators

Naive event estimates the count by dividing the number of ON events in a test sequence by the mean count in calibration single-molecule. Dark-time first merges events separated by an OFF gap no longer than an input-specific threshold, then divides the grouped event count by its calibration mean. The gap thresholds are decided by high quantile of internal OFF gaps in calibration data; each gap is assigned to the input at its first OFF frame, including gaps that cross an input switch. Simulations use independently generated, model-matched singleton calibration, whereas experiments use the training ROIs. Both estimates are rounded to the nearest integer and clipped to their configured count ranges, so an empty sequence returns the lower allowed count.

#### 5.4 Hummer estimator

The general Hummer model [6] uses the number $n$ of ON episodes after the first light-up. For a singleton,

$$p_1(0) = p_0, \qquad p_1(n) = (1 - p_0)p(1 - p)^{n-1} \quad (n \geq 1).$$

With $w_1(z) = \sum_n p_1(n) z^n$, the count model is

$$w_N(z) = w_1(z) \left[ q + (1 - q) z \, w_1(z) \right]^{N-1}.$$

The single-molecule distribution is fitted first, followed by likelihood calibration of $q$ using separate dimer data: independently generated model dimers for simulation and OR-composited training pairs for experiment. We also use MLE to estimate the count. Calibration is conditional on observing a first light-up; empty calibration traces are excluded and empty test traces produce invalid returns.

#### 5.5 Rollins estimator

The Rollins comparison [2] uses the transitions $I \to A$, $A \to D$, $D \to A$ and $A \to B$, with fixed rates during count inference, which provide the basic dynamics framework for our work. It also uses aggregate to do the counting work. The dwell-time likelihood propagates between dark and bright blocks and includes a missed-bright-event correction,

$$Q_{dd}^{\text{eff}} = Q_{dd} + Q_{db} \left( \int_0^{t_d} e^{Q_{bb}s} \, \mathrm{d}s \right) Q_{bd},$$

where $t_d$ is one effective frame interval. Rates are fitted by maximizing the single-molecule likelihood using independent model-generated calibration traces for simulation and training ROIs for experiment, then held fixed while scanning candidate counts. The initial state places all molecules in $I$; the terminal factor selects the all-bleached state without using the observed final dark-dwell duration. Sequences without a bright event or ending in a bright frame are invalid under this endpoint convention.

#### 5.6 Patel four-state shared-bleaching variant

The Patel comparison [7, 8] uses a time-homogeneous four-state model with a common bleaching rate from all unbleached states, without BIC model selection or input dependence, which is the same dynamic model as main work IDFHMM. We also adjusted their open-source code about emission generator matrix to include the dark-state bleaching exits consistently; the source ON-slice approximation was otherwise retained. Kinetic rates, the observation threshold, the false-positive probability and the initial-state probabilities are fitted jointly to single-molecule calibration likelihood, then fixed for counting.

The counting statistic is the total number of ON frames, $l = \sum_t Y_t$. The calibrated singleton count distribution is convolved across candidate molecule counts, and the likelihood maximum is selected within an observation-dependent search interval. This part is also from their open-source code.

#### 5.7 Adaptation of the Yang event-frequency estimator

We used the fitting-free event-frequency estimator of Yang et al. [9], with the following adaptations for our benchmarks. The estimator was applied directly to binary OR-composite trajectories. Gating preceded event grouping, with the published 500-ms separation criterion retained.

All available frames were used in each condition, including 9,887 frames (424.034 s) for the main benchmarks. Single-molecule normalization was recalculated using the same setting and same traces as other methods.

For integer-count evaluation, the continuous estimate $\widetilde{N}$ was converted using $\widehat{N} = \lfloor \widetilde{N} + 1/2 \rfloor$. This conversion was introduced for our benchmark; zero estimates were allowed without upper-count clipping. No additional time-dependent photobleaching correction was applied.

#### 5.8 Intensity-based SMPB comparison

SMPB estimates molecule counts from intensity steps using quickPBSA [10]. Experimental intensity composites sum the corrected source-ROI intensities and add a separately sampled background fluctuation, centred by its temporal median and scaled by the background ROI area. The single-molecule step scale is calibrated by median aggregation of positive intensity drops at ON-to-OFF transitions in training traces, with the ON/OFF median contrast as a fallback. This scale sets the preliminary detection threshold before step refinement and count estimation. Successful package outputs are retained and clipped to the configured count range; other outputs are treated as invalid returns. SMPB is evaluated only on experimental composites because the simulation model only provides binary data. Its results are reported separately in Supplementary Table 1.

**Supplementary Table 1**: SMPB performance on experimental composites. Accuracy includes nonreturns as incorrect; MAE uses valid returns only.

| True $N$ | Valid returns | Exact accuracy (%) | MAE |
| ---: | ---: | ---: | ---: |
| 1 | 11/200 | 5.0 | 0.091 |
| 2 | 18/200 | 2.0 | 0.778 |
| 3 | 38/200 | 1.5 | 1.789 |
| 4 | 34/200 | 0.0 | 2.588 |
| 5 | 30/200 | 0.0 | 3.433 |
| 6 | 36/200 | 0.0 | 4.222 |
| 7 | 33/200 | 0.0 | 5.576 |
| 8 | 28/200 | 0.5 | 5.964 |
| 9 | 20/200 | 0.0 | 7.450 |
| 10 | 24/200 | 0.0 | 8.292 |
| 11 | 12/200 | 0.0 | 9.083 |
| 12 | 15/200 | 0.0 | 9.733 |
| 13 | 21/200 | 0.0 | 10.714 |
| 14 | 17/200 | 0.0 | 11.529 |
| 15 | 14/200 | 0.0 | 12.857 |
| 16 | 14/200 | 0.0 | 13.286 |
| 17 | 13/200 | 0.0 | 15.154 |
| 18 | 11/200 | 0.0 | 16.000 |
| 19 | 16/200 | 0.0 | 16.188 |
| 20 | 11/200 | 0.0 | 17.636 |

#### 5.9 Bayesian nonparametric intensity-trace counting

We ran the archived `organized` release of FluorophoreCounter (commit `0e9137f`) [4, 11] on the same background-corrected experimental intensity composites $I_{r,t}$ used for SMPB. From the calibration ROIs, the initial single-fluorophore brightness was set to 44.5 ADU (median ON/OFF contrast) and the empirical Gamma scale to $g = 0.94418$ (median ratio of OFF-frame corrected-intensity variance to raw OFF median intensity, distinct from hardware camera gain). Inference used the published four-state model with paired trajectory updates (`num_states=4`, `num_together=2`, bright-state prior mean $(0, 1, 1, 0) \times 44.5/g$), random batch partitioning (seed `20261208`, as parameters are shared within a call), safe rejection of rare non-finite HMC brightness proposals (199 of 400000 sweeps), and post-burn-in maximum a posteriori (MAP) count reporting.

Unlike SMPB, Bayesian nonparametric counter returned valid estimates for all 200/200 composites at $N_{\text{true}} = 20$ without reaching the upper load limit (0/200 at 30; range 6–28; median 14, IQR 12–18), achieving 4.5% exact accuracy and an MAE of 5.805 (95% credible-interval coverage 28.0%; posterior-median sensitivity check: 5.5% accuracy, MAE 5.620; Supplementary Fig. 5). This gap relative to IDFHMM reflects the time-homogeneous transition model (which ignores the synchronized potential waveform) and deviations of experimental brightness heterogeneity and background fluctuations from a homogeneous Gamma emission model.

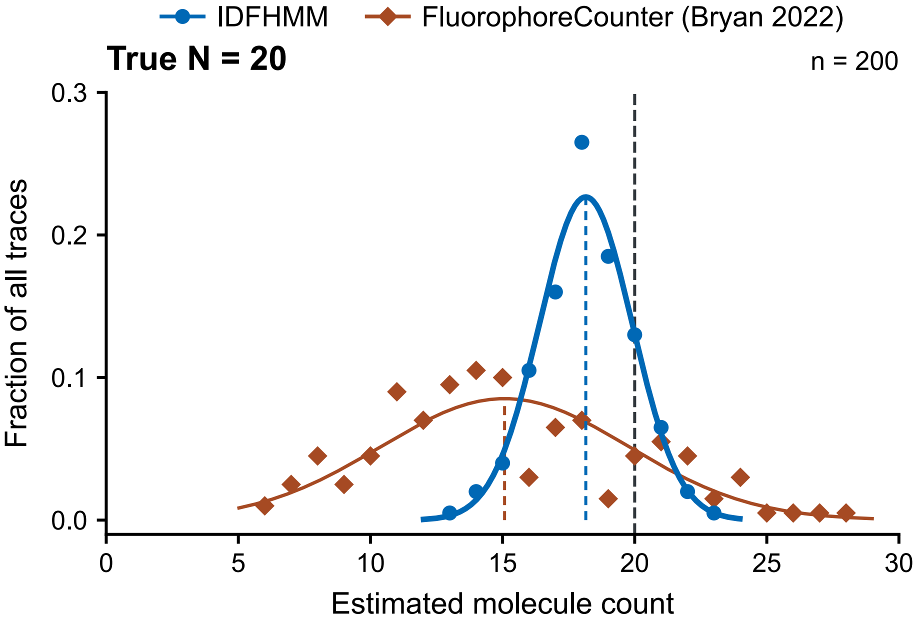


**Supplementary Fig. 5**: **Comparison of Bayesian nonparametric counter and IDFHMM on** 200 **paired experimental composites at** $N_{\text{true}} = 20$**.** Distribution of returned count estimates for IDFHMM (13.0% exact accuracy, MAE 2.09) and the Bayesian nonparametric intensity-trace method of Bryan et al. [4] (4.5% exact accuracy, MAE 5.81; 200/200 valid returns), with the ground-truth count ($N_{\text{true}} = 20$) marked by the dashed line.

**Supplementary Table 2**: Paired comparison of intensity-based methods and binary HMM baselines on the same 200 experimental composites at $N_{\text{true}} = 20$ (9887 frames). Exact accuracy counts nonreturns as incorrect; MAE is computed over valid returns.

| Method | Input type | Valid returns | Exact accuracy (%) | MAE |
| --- | --- | ---: | ---: | ---: |
| IDFHMM (this work) | Binary + potential | 200/200 | 13.0 | 2.090 |
| FHMM (input-marginalized) | Binary only | 200/200 | 6.5 | 2.415 |
| Bryan et al. 2022 (MAP) [11] | Intensity (Gamma BNP) | 200/200 | 4.5 | 5.805 |
| Bryan et al. 2022 (post. median) | Intensity (Gamma BNP) | 200/200 | 5.5 | 5.620 |
| SMPB (quickPBSA) [10] | Intensity (steps) | 11/200 | 0.0 | 17.636 |
